# How many donors does a single-cell perturbation study need? Guaranteed bounds on responding cell proportions

**DOI:** 10.64898/2026.12.20.775644

**Authors:** Guangzheng Weng, Yufei Zhao, Gi-Hoon Nam, Jessica Jingyi Li, Patrick C. Martin, Kyoung Jae Won

**Affiliations:** Korea University College of Medicine, Seoul, Republic of Korea; Beijing Wiseheart Medval Biotechnology Co., Ltd, South Building, Aoruijin Building, Life Park Road, Changping District, Beijing, China; Department of Research and Development, SHIFTBIO Inc., Seoul, Republic of Korea; Biostatistics Program, Public Health Sciences Division, Fred Hutchinson Cancer Center, Seattle, WA 98109, USA; SciLifeLab, 17121 Solna, Sweden; Women’s Guild Lung Institute, Cedars-Sinai Medical Center, Los Angeles, CA 90069, USA; Department of Computational Biomedicine, Cedars-Sinai Medical Center, Los Angeles, CA 90069, USA

**Author notes:** **Corresponding authors**, Gi-Hoon Nam, E-mail address, Kyoung Jae Won.

## Abstract

Paired single-cell RNA sequencing studies, in which each donor contributes both treated and untreated cells, can reveal which cell types respond to a perturbation and in what proportion. Although such designs are widely used to study drug and other perturbation responses, reported proportions often carry no statistical guarantee because each cell is measured in only one condition and too few donors are studied. We develop BoundCell, a framework that addresses both problems by combining sharp bound theory with sequential donor-level testing to deliver a guaranteed minimum proportion of responding cells at a controlled error rate. In published paired studies, BoundCell determined the number of donors needed to support each claim. For a fixed total number of cells, BoundCell found that spreading cells across more donors raised the bound more than sequencing more cells per donor. In simulations where all donors responded identically, the number of donors needed to support a given claim rose steeply as the per-cell effect weakened. In random splits of control cells with no true effect, BoundCell had a false-positive rate of 0.006%, compared with up to 95% for threshold-based methods. BoundCell helps researchers decide when they have recruited enough donors to support their claim.

## Introduction

Paired designs, in which each donor contributes both treated and untreated cells, offer a principled way to study cellular responses in single-cell RNA sequencing (scRNA-seq). By profiling the same donor’s cells with and without perturbation, such designs control for inter-individual variation and can reveal which cell types respond to treatment and to what degree^1^. Despite these advantages, reported proportions of responding cells usually carry no statistical guarantee, and guidelines for determining how many donors a paired single-cell study requires remain lacking. For example, how many donors are needed to claim, at a controlled error rate, that at least 20% of a donor population’s cells respond? Existing power frameworks for scRNA-seq focus on detecting differential gene expression and do not address either question^2^.

To characterize current practice, we surveyed 87 published single-cell perturbation studies in which human donors contributed both treated and untreated cells in a paired design (Supplementary Table 1). Forty-seven of the 87 reported the proportion of responding cells or a related quantity. The most common approaches were enumerating cells above a predefined expression threshold or identifying cells in clusters enriched in the treated condition. Neither approach, however, provides a statistical guarantee. Among the 77 studies with a known donor count, the median number of paired donors was three (interquartile range 2–6), and 54 (70%) included four or fewer. Of the 47 studies that reported a proportion or a related measure, only two provided intervals that accounted for differences between donors. For example, a study of plasmacytoid dendritic cells from three donors reported that approximately 24% of cells belonged to an interferon-producing population after 6 hours of influenza virus stimulation^3^. However, because some cells may already have been interferon-producing, the 24% alone cannot tell us how many became interferon-producing in response to the virus.

These studies face two compounding problems. The first is within-donor. Because each cell is measured in only one condition, the pairing between control and treated cells is unobserved, and different pairings of the same cells can yield very different proportions. The second is across-donor. Because donors differ in genetics, environment, and baseline cell state, a proportion estimated from a small cohort may reflect those individuals rather than the broader population, and no accumulation of cells compensates for too few donors. Together, these two sources of uncertainty mean that a reported proportion may overstate both what the data support within a donor and what would hold in the broader population. To our knowledge, no existing method provides guarantees against both at once.

We develop BoundCell, a framework that quantifies the guaranteed range of responding cells within a donor and propagates this to the broader population at a controlled error rate. Within each donor, BoundCell applies the Makarov bound^4^ and the theory of sharp bounds^5^ to compute the minimum proportion of responding cells from the distributions of a per-cell score (e.g. an interferon gene-set score) in treated and control cells. It guarantees that no method can certify a higher proportion from the same data without additional assumptions. Because it never pairs cells, it does not need a model to predict treated profiles or match cells across conditions^6–10^. To generalize beyond the studied donors, BoundCell treats each donor as an independent unit of evidence and accumulates support for a target claim sequentially, stopping as soon as the evidence is sufficient. Therefore, the number of donors is not fixed in advance but determined by the evidence as it accumulates.

BoundCell can be used in two ways. For a planned study with a fixed target claim (e.g. at least 20% of cells respond), the researcher adds donors sequentially and BoundCell signals when to stop. If the study reaches its donor budget first, the researcher reports insufficient evidence. For existing data, BoundCell reports a lower bound for the donors studied. If these donors were sampled independently from a stable population, it can also give a lower bound for that population (Methods).

Using three published paired studies^11–13^, we show how BoundCell determines the number of donors needed to support a claim. Reallocating a fixed number of cells across more donors showed that donor number, more than cell number, limits what can be claimed. In simulations, we identify the factors that govern this number, including effect size and donor variation. We then show that BoundCell’s guarantee holds under challenging conditions and use it to audit cell-mapping methods, some of which report proportions the data rule out. Together, these results establish BoundCell as a practical tool for designing and interpreting paired single-cell studies.

## Results

### BoundCell provides guaranteed lower bounds on cellular response in paired scRNA-seq

Single-cell studies routinely report the proportion of cells that respond to a perturbation, typically by counting cells above an expression threshold or assigning cells to treatment-enriched clusters. Neither approach provides a statistical guarantee, so a reported proportion may be an artifact of the method or of the donors studied. BoundCell sets a standard for what a paired single-cell study can claim and how many donors it needs using the scores assigned to each cell. A cell responds if its score would be higher under treatment than under control, and a decrease is analyzed by reversing the sign of the score (Methods).

Because each cell is measured only once, the pairing between control and treated cells is unobserved. The same set of control and treated cells can be mapped through different pairings. For instance, one pairing has every cell rise (100% responding) and another has only four cells rise (40% responding), yet both produce identical score distributions (Fig. 1A). This shows that a statistical guarantee cannot rely on mapping cells between conditions. BoundCell resolves this by asking what the distributions themselves imply, without committing to any pairing. If 40% of control cells but none of the treated cells fall below a given score threshold, then at least 40% of cells must have crossed that threshold, regardless of how cells are paired. BoundCell takes the largest such gap across all thresholds as the guaranteed minimum. In Fig. 1A, for instance, the largest gap is 40% and the second pairing has exactly 40% of cells responding. The distributions alone therefore cannot establish a higher minimum, which is what makes the bound sharp^4,5^.

**Fig. 1.**
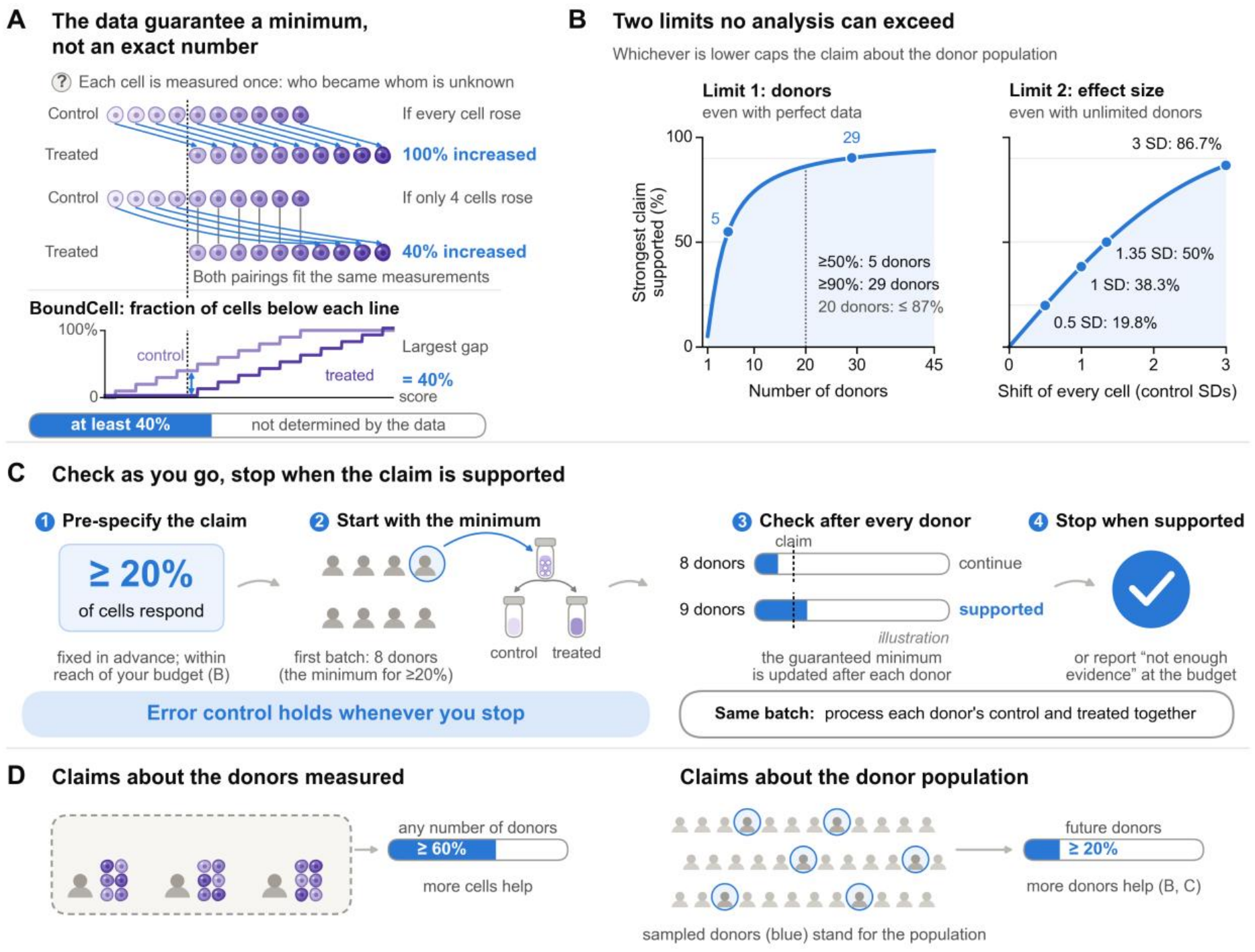
BoundCell provides guaranteed minimum proportions of responding cells. **A**, The same 10 control and 10 treated cells can fit different pairings: 100% (upper) and 40% (lower). Blue arrows show increases and gray lines show unchanged scores. Bottom, fraction of cells below each score line. At the dashed line, 40% of control but no treated cells lie below. BoundCell takes the largest gap over all lines. **B**, Two limits cap the strongest claim about the donor population. The first depends on donor number (left): with few donors, even perfect data cannot support a strong claim. The second depends on effect size (right): if the treatment shifts cells only slightly, the distributions overlap too much to certify a large responding fraction. Whichever limit is lower applies. The left curve shows the largest target that can be supported in every paired study with known, perfectly separated score distributions at α = 0.05. The right curve assumes two normal distributions with equal variance. **C**, Given a target claim (here, ≥20% of cells respond), the researcher processes each donor’s two samples in the same batch. BoundCell checks the evidence after the first eight donors and after each additional donor. In this example, the study continues at eight and stops at nine. If the budget is exhausted first, the result is insufficient evidence. The 5% error rate covers all checks together. **D**, BoundCell handles two kinds of claim. A claim about the donors measured describes only those individuals and improves with more cells (left). A claim about the donor population generalizes beyond the study and requires more donors (right). Values in C and D are illustrative.

Within each donor, BoundCell applies the Makarov bound^4^ and the theory of sharp bounds^5^ to the score distributions of control and treated cells, yielding the minimum proportion of responding cells that is consistent with any possible pairing (Methods). The Makarov bound is a result in probability theory that gives the sharpest possible limits on the distribution of a difference between two random variables when only their marginal distributions are known. It has been used in econometrics to bound the distribution of individual treatment effects when each person is observed under only one condition^4,5^. Here the two variables are the scores the same cell would have under control and treatment. We assume that each donor’s cells are randomly divided between conditions. For donor D, *F*_*D*_(*t*) and *G*_*D*_(*t*) give the proportions of control and treated cells, respectively, with scores at or below t. The proportion of responding cells for this donor (*θ*_*D*_) has the lower bound

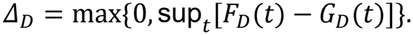

In practice, we measure only a sample of each donor’s cells. By chance, the gap between the two groups can look larger in the sample than it really is. BoundCell adjusts each donor’s lower bound for this sampling error, and the adjustment gets smaller as more cells are measured (Methods).

Claims about the donor population face a separate limit set by the number of donors (Fig. 1B, left). Because each donor is one independent observation about the population, no method can guarantee support for a target above *α*^1/*N*^ with *N* donors at error level *α*, even when every donor’s score distributions are known and perfectly separated^14,15^. With three donors (the median in our survey), this limit is 37% at *α* = 0.05. Suppose 37% of donors had every cell respond and the rest had none, so that 37% of cells respond on average. All three donors in a study would then be responders in about 5% of studies (0.37^3^ ≈ 0.051), and their data would look the same as if every donor had responded. Establishing that more than 50% of cells respond requires at least five donors, no matter how many cells are measured.

The size of the treatment effect imposes a further independent limit (Fig. 1B, right). Suppose control scores are normally distributed and treatment raises every cell’s score by *d* control standard deviations (SD). Every cell then responds, but the two distributions overlap, so a pairing with fewer responding cells could produce the same distributions. The largest proportion that the two distributions alone can establish is 2*Φ*(*d*/2) − 1, where Φ is the standard normal cumulative distribution function. For a shift of 1 SD, this is only 38.3%. More donors or more cells cannot raise this limit, because neither reveals the missing cell pairing.

For the population-level problem, BoundCell treats each donor as a single independent observation. It evaluates donors sequentially, adding one at a time, and at each step asks whether the accumulated evidence supports the researcher’s target claim (e.g. at least 20% of cells in the population respond) (Fig. 1C). Evidence is quantified as an e-value, a non-negative statistic that starts at one and is updated multiplicatively with each donor (Methods). For each new donor, BoundCell compares control and treated cells at a control-score percentile chosen from the earlier donors, so the comparison is not tuned to the new donor (Methods). A donor whose gap exceeds the target raises the e-value, and a donor below the target lowers it. The claim is supported as soon as the e-value reaches 1/α, which is 20 at α = 0.05. If the true average is below the target, the chance of ever reaching this value is at most α, however often the data are checked^16–18^. At each check, the guaranteed minimum for the population is the largest target whose e-value is then at least 1/α. Because each donor can raise the e-value by at most a fixed factor, BoundCell needs at least 8 donors for a 20% claim and 13 for a 50% claim, even with perfectly separated score distributions and 200 cells per donor per condition (Methods; Supplementary Table 2). The five-donor limit above can be reached by an analysis that reports nothing unless every donor’s data are perfectly separated. BoundCell needs more donors because it still gains evidence when responses are partial or donors differ.

BoundCell reports two kinds of guaranteed minimum (Fig. 1D). For the donors measured, we calculate a sampling-adjusted lower bound for each donor and average those bounds. For the population, we use the sequential test to ask what proportion of cells would respond on average if we recruited other donors from the same source. In both cases, each donor is weighted equally, so a donor with 100 cells counts just as much as one with 1,000.

### BoundCell determines donor requirements for guaranteed response claims

We selected three published studies with paired scRNA-seq data and applied BoundCell using an external gene-set score for each response (Methods; Supplementary Table 3). Randolph et al.^11^ infected blood cells from 90 donors with influenza A virus; we analyzed CD4 T cells with an interferon-α score. Aquino et al.^12^ performed a similar experiment in 222 donors; we analyzed B cells with the same score. Soskic et al.^13^ stimulated naive CD4 T cells through the T-cell receptor (TCR); we analyzed the 105 donors with both conditions using a T-cell activation score.

To compare responses across studies and simulations, we expressed each donor’s largest observed gap as an equivalent shift in SD. This is the shift between two normal distributions of equal variance that would produce the same gap. The median shifts were 4.2 SD for Randolph, 4.2 SD for Aquino and 3.2 SD for the Soskic dataset. Of the 417 donors, 416 had an equivalent shift above 0.5 SD (Supplementary Fig. 1). In the normal model, a uniform shift of about 0.5 SD is needed for the distributions to establish a 20% response (Fig. 1B). Almost every donor therefore responded in these datasets.

We added donors in a random order fixed in advance with a budget of 45 donors (Methods). In all three studies, the ≥20% claim was supported at the eighth donor, the earliest possible stop (Fig. 2A–C). At 8 donors, the guaranteed minimum was 23% for Randolph, 25% for Aquino and 21% for the Soskic dataset. Continuing past the stopping point to 45 donors raised it to 79.5% for Randolph, 80.1% for Aquino and 71.0% for the Soskic dataset. The bound did not rise monotonically. In Soskic, it fell slightly between donors 41 and 42 (Fig. 2C), because donors with weaker responses can temporarily reduce the accumulated evidence. The earlier claim remains valid because the guarantee covers all checks together (Methods).

**Fig. 2.**
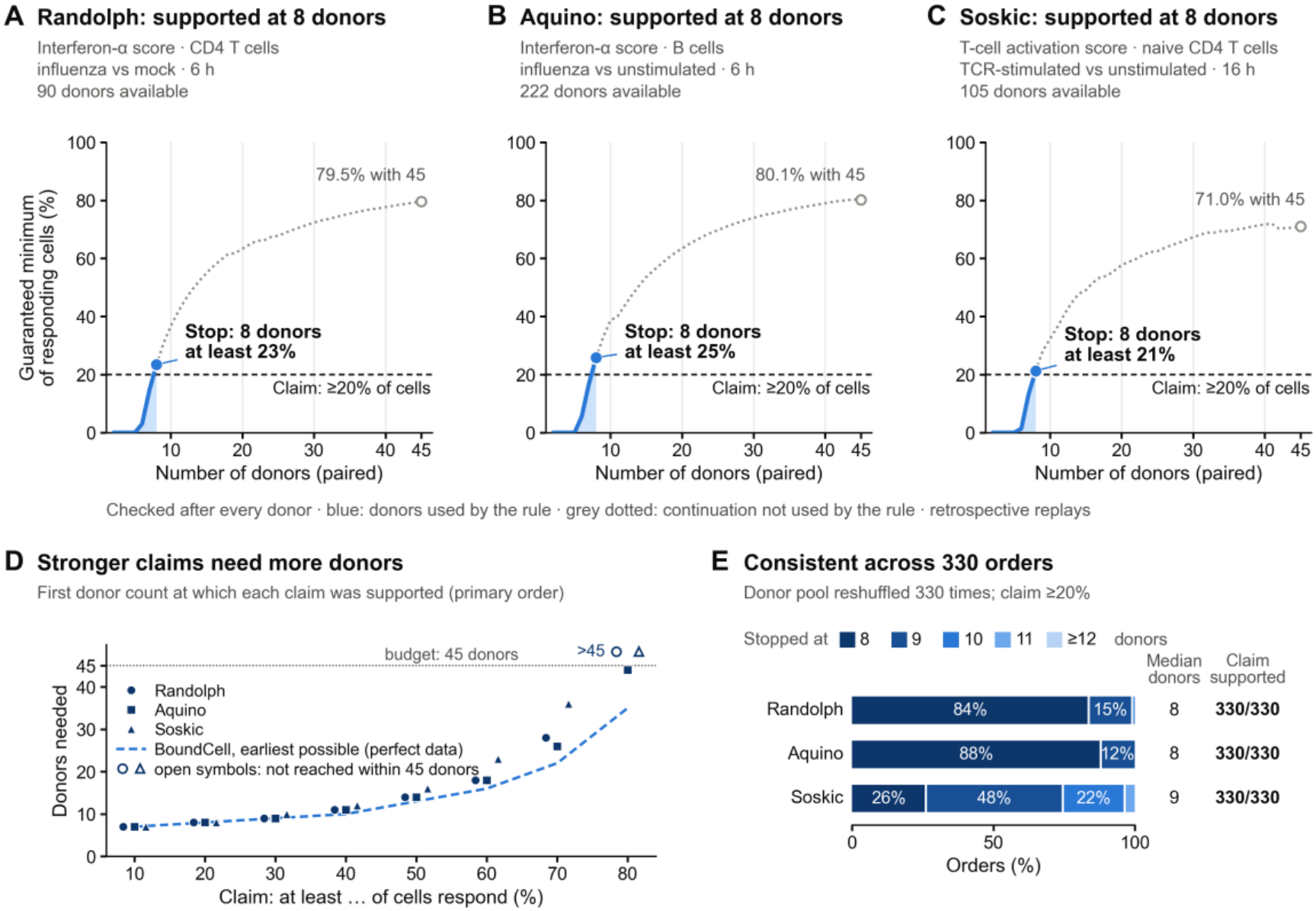
BoundCell determines the number of required donors for a given response claim. A–C, Lower bounds for the donor population as donors were added in a fixed order in Randolph (**A**), Aquino (**B**) and Soskic (**C**). The dashed horizontal line marks the ≥20% claim threshold. The blue line ends at the first check that supported the claim (filled point). The gray dotted line continues to 45 donors (open circle). **D**, First donor count supporting each target from 10% to 80%. The 10% target was reached at donor 7 in all three studies, before the first possible stop for the 20% target. The dashed line shows the earliest possible stop with perfectly separated scores and 200 cells per donor per condition. Open symbols above 45 mark targets that were not reached within the budget. **E**, Stopping points for the ≥20% claim across 330 random donor orders. Bars show the distribution of stopping donor counts. The columns on the right show the median stopping count and the number of orders in which the claim was supported.

We next examined how many donors were needed to support stronger claims along the same trajectories (Fig. 2D). The 50% claim took 14 donors in Randolph and Aquino and 16 in Soskic. A 70% claim needed 28, 26 and 36 donors for Randolph, Aquino and Soskic, respectively. Only the Aquino dataset supported 80% within 45 donors (at the 44^th^). With perfectly separated scores and 200 cells per donor per condition, the earliest possible stops were 13 donors for 50% and 22 for 70% (dashed line in Fig. 2D).

To assess the robustness to the recruitment order, we repeated the ≥20% analysis across 330 random orderings of each donor pool. With each study’s main score, every ordering stopped between donor 8 and donor 11 (Fig. 2E). The most common stopping point was donor 8 for Randolph (84% of orders) and Aquino (88%), and donor 9 for Soskic (48%).

The number of donors also depended on the score. In Soskic, we compared the T-cell activation score with an interferon-α score. With the fixed donor order (Fig. 2C), the 20% claim needed 8 donors with the activation score and 11 with the interferon-α score, and the 50% claim needed 16 and 28 (Supplementary Fig. 2a). Across the 330 orders, the medians were 9 and 10 donors for the 20% claim and 18 and 27 for the 50% claim (Supplementary Fig. 2b). The difference in donors needed between the two scores grew with the strength of the claim.

### BoundCell’s donor requirements depend on effect size and donor variation

We next asked how the cellular response pattern and donor variation jointly affect the number of donors required. We crossed four cellular response patterns with four patterns of donor variation, giving 16 settings (Fig. 3A). In responding donors, scores rose by 1, 0.6 or 0.4 SD in every cell or by 2 SD in a randomly chosen 40% of cells. Donors could respond alike (uniform response) or differ in the spread of their cell scores (variable noise). In a third pattern, one in ten donors responded in reverse. In the fourth, one in five showed no response. The lowest true response proportion was 32% (40% of cells responded in four out of five donors and none responded in the rest). The 20% claim was therefore true in all 16 settings. We simulated 2,000 studies per setting, each with up to 1,000 donors and 200 cells per donor per condition. Checks began at donor 8 and continued after each additional donor (Methods).

**Fig. 3.**
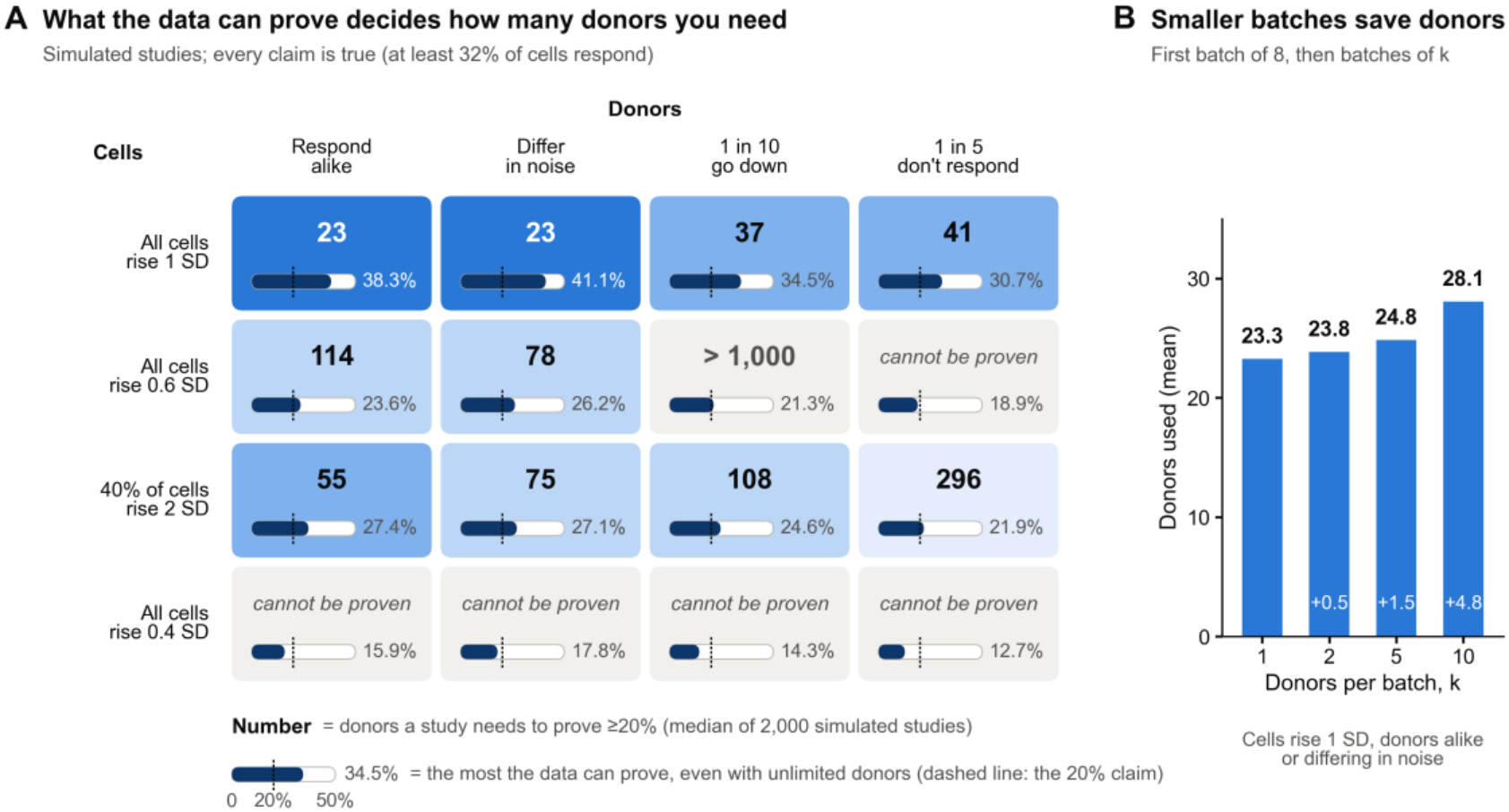
Effects of response size, donor variation and batch size on the number of donors needed. **A**, Simulated paired studies in a 4 × 4 factorial design crossing four response patterns (rows) with four patterns of variation between donors (columns). Each tile reports the median number of donors needed to support the ≥20% claim across 2,000 simulated studies (bold number), and the bar shows the maximum proportion the data can establish (dashed line marks the 20% claim threshold). Gray tiles labeled “cannot be proven” have ceilings below 20%. In the tile labeled “>1,000”, the ceiling is 21.3%, but only 0.2% of studies reached the target within 1,000 donors. **B**, Effect of batch size on donor usage, evaluated under the uniform-response and variable-noise conditions from the 1 SD setting. Donors were added in batches of 1, 2, 5 or 10 after an initial batch of 8. The mean number of donors is shown. The means combine six settings with 10,000 studies each. White labels give the extra donors used relative to checking after every donor, calculated from the rounded means.

The ceiling on what the data can establish is fixed by the score distributions alone and determines how many donors are needed (bars in Fig. 3A). When every cell’s score rose by 1 SD and donors responded alike, the ceiling was 38.3%, and BoundCell supported the 20% claim after a median of 23 donors. A rise of 0.6 SD lowered the ceiling to 23.6%, just above the target, and the median rose to 114 donors. With a rise of only 0.4 SD, the treated and control distributions overlapped so much that the data could establish at most 15.9% responding cells, below the 20% target, and none of the 2,000 studies reached it within 1,000 donors (Fig. 3A, left column). In general, the higher the ceiling, the fewer donors were needed.

Donors who responded in reverse or did not respond at all could reduce the evidence accumulated so far. With a 1 SD shift, the median number of donors needed was 23 both when donors responded alike and when the spread of cell scores varied. It rose to 37 when one in ten donors responded in reverse and to 41 when one in five did not respond (Fig. 3A). When only 40% of cells rose by 2 SD, the medians ranged from 55 to 296 donors. Donors who responded in reverse could also bring the ceiling closer to the target. For a 0.6 SD shift, the ceiling fell from 23.6% to 21.3% when one in ten donors responded in reverse, and only 0.2% of studies reached the target within 1,000 donors (Fig. 3A).

In practice, donors are often recruited and sequenced in batches, so evidence can be checked only after each batch. We tested batch sizes of 1, 2, 5, and 10 under the uniform-response and variable-noise conditions from the 1 SD setting, starting with an initial batch of 8 (Fig. 3B). We ran these in six settings that also varied the spread of donor baselines (SD 0.3 or 1) and the number of cells per donor and condition (200 or 1,000; Methods). Averaged over the six settings, studies used 23.3 donors when checked after each donor and 28.1 when checked after each batch of 10. A study that adds 10 donors after the first 8 must wait until donor 18 to check again, even if donor 9 would have been enough. In every setting, all simulated studies supported the claim within 45 donors (Methods).

In the 0.4 SD setting, we fixed the two distributions and varied the correlation between each cell’s control and treated scores, so that 61% to nearly 100% of cells responded (Supplementary Fig. 3a). Rank matching, which pairs the lowest control score with the lowest treated score and so on, gave a median of 98.8% at every correlation. BoundCell’s median population lower bound stayed at 7.8% after 45 donors, and rose to 28.6% and 78.4% for shifts of 1 and 3.5 SD (Supplementary Fig. 3b,c). This shows that a method that assumes a pairing can report a confident answer the data cannot support, whereas BoundCell reports only what holds under every possible pairing.

### Donor number, more than cell number, determines what can be claimed

Sequencing more cells per donor is a potential alternative to recruiting more donors. In Randolph, Aquino and Soskic^11–13^, we randomly sampled up to 5, 10, 20, 50 or 100 cells per donor per condition. We then compared median stopping counts across 330 donor orders (Fig. 4A). For the 20% claim, using all available cells instead of 5 per donor per condition saved at most one donor. For the 50% claim, most of the gain came from increasing the number of cells to 20 per donor per condition. In Soskic, for example, the median fell from 23 donors with 5 cells per condition to 19 donors with 20 cells and 18 donors with all available cells.

**Fig. 4.**
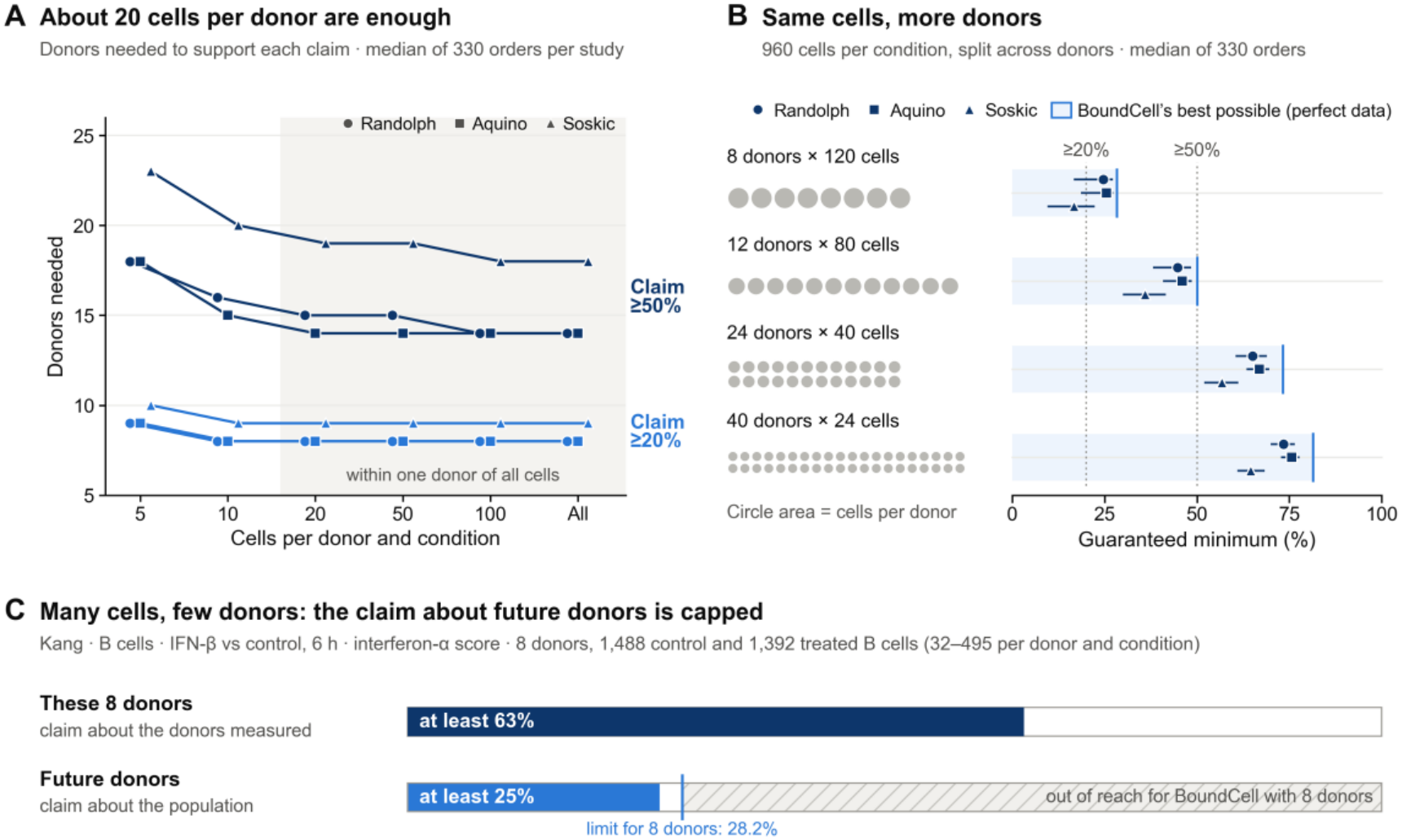
Cell allocation and the limits of population claims. **A**, Donors needed to support ≥20% and ≥50% response claims as a function of cells per donor per condition, evaluated in three published studies. Each point is the median stopping count among orders that reached the target within 45 donors. Of 330 orders per setting, one failed to reach the 50% target in Soskic with five cells per donor per condition. Gray band, 20 or more cells per donor and condition, where every study is within one donor of its value with all cells. **B**, Fixed total cell budget (960 cells per condition) redistributed across donors. Each row shows a different allocation; circle area is proportional to cells per donor. Points and horizontal lines, median and 10th–90^th^ percentiles of the guaranteed minimum over 330 orders; the light blue band extends to the largest lower bound attainable with perfectly separated scores (blue line). Dotted lines mark the 20% and 50% targets. In all three studies, allocating cells across more donors raised the median lower bound. **C**, BoundCell applied to the Kang dataset, measuring B-cell responses to IFN-β in 8 lupus patients (1,488 control and 1,392 treated B cells; 32–495 cells per donor per condition). The bound for these eight donors is 63%. The population bar shows the lowest bound across the 40,320 donor orders, rounded down to 25%. The median across orders was 26.0%. The blue mark shows the highest population lower bound attainable in any donor order with these cell counts and perfectly separated scores (28.2%). The hatched region lies beyond that limit.

We next fixed the total at 960 cells per condition and compared four allocations: 120 cells from each of 8 donors, 80 from 12, 40 from 24 and 24 from 40 (Fig. 4B). Despite identical total cell counts, the median population lower bound increased with donor number in all three studies. In the Randolph dataset, for instance, the median bound rose from 24% with 8 donors to 73% with 40. Even if every donor’s scores had been perfectly separated, the 8-donor design could not have supported a 50% claim with BoundCell (blue line in Fig. 4B).

### BoundCell quantifies guaranteed responses for sampled donors and the broader population

BoundCell can answer two distinct questions from the paired single-cell data: what proportion of cells responded in the donors measured, and what proportion responds in the broader population. We applied BoundCell to B cells from 8 lupus patients in Kang et al.^1^, who profiled cell-type-specific responses to IFN-β (up to 495 B cells per patient and condition; Fig. 4C). We used the Hallmark interferon-α response gene set to score the B cells in the treated and control portions of each blood sample. Giving each patient equal weight, we found that at least 63% of B cells responded on average across the 8 patients. With the same definition of response, the lower bound for the wider patient population was 25% (Fig. 4C). Because the published data do not include a recruitment order, we report the lowest bound across all 40,320 possible orders of the 8 patients (Methods).

For the 8 patients themselves, the data also supported a stronger definition of response, in which a cell’s score must rise by more than a set amount, measured in units of each patient’s control SD. At least 61% of B cells rose by more than 0.5 SD, and at least 50% by more than 3.3 SD (Supplementary Fig. 4).

The population bound is low, but not because Kang’s data are weak. Even if every treated cell had scored above every control cell, BoundCell could not have guaranteed more than 28.2% with these 8 patients and their cell numbers, because each patient can raise the guaranteed minimum only by a limited step (Methods). Measuring more B cells from the same 8 patients could narrow the uncertainty about those patients. To claim that at least 50% of B cells respond in lupus patients, BoundCell would need about 13 patients, even if every B cell responded and the data were perfect (the 50% point of the dashed line in Fig. 2D). A small study can therefore report a strong, guaranteed result about its own donors, and it also learns how many more donors a claim about the population would require.

### Testing the guarantee and checking model predictions

We next tested the guarantee across 14 simulated scenarios designed to challenge it, including no treatment effect, response proportions near the 20% boundary, and non-responding donors (Fig. 5A; Supplementary Table 4). In each scenario, we simulated 50,000 experiments and checked whether the bound exceeded the true responding proportion at any point up to 80 donors. By Ville’s inequality^16^, the guarantee must hold in at least 95% of experiments. It exceeded this in every scenario. In 9 of the 14 scenarios, the guarantee held in all 50,000 experiments (100%). In the other five, in which every cell responded in some donors and none responded in the others, the guarantee held in 99.3–99.4% of experiments.

**Fig. 5.**
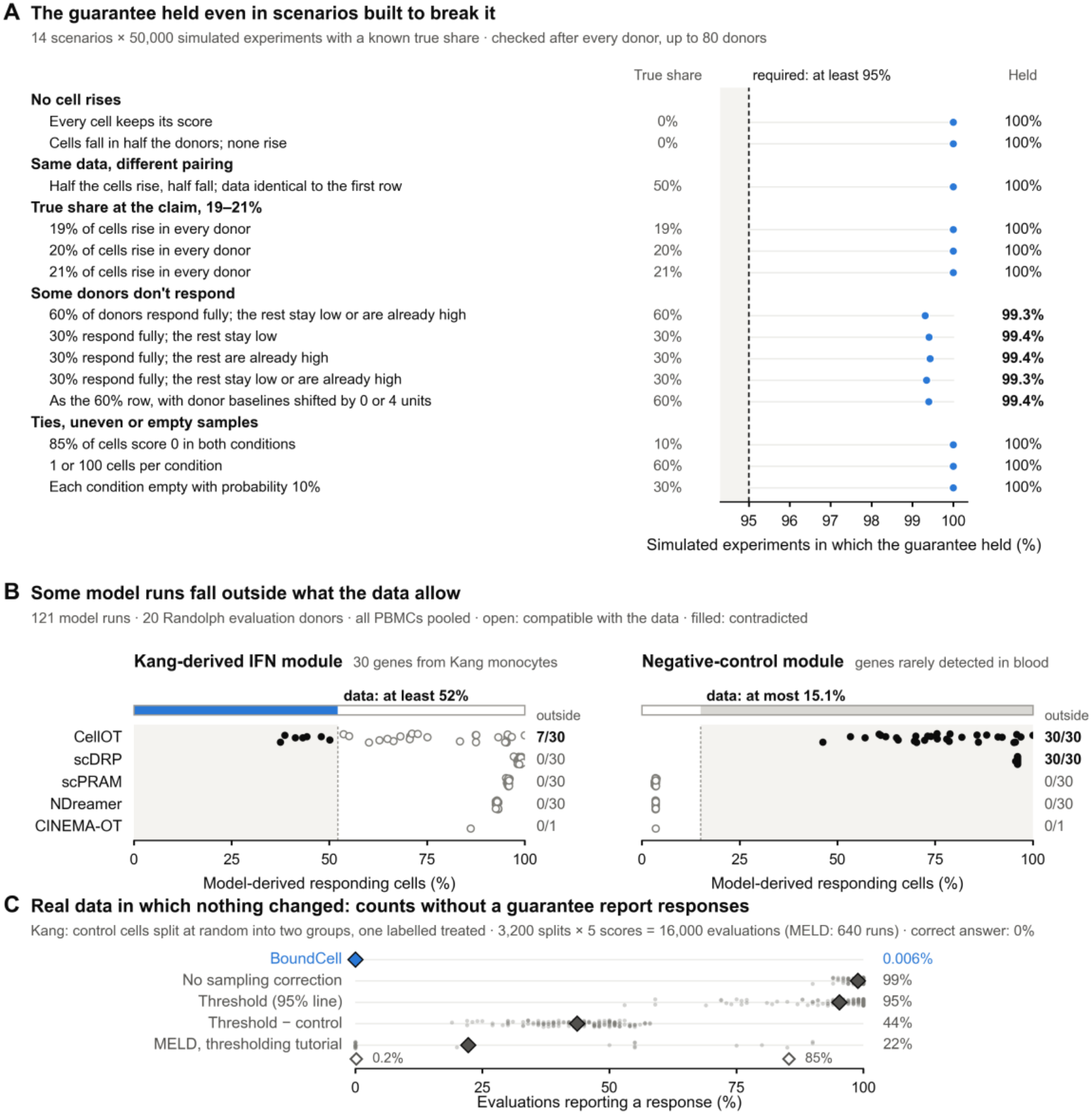
Testing the lower bound and checking model predictions. **A**, Proportion of simulated experiments in which BoundCell’s guaranteed minimum never exceeded the true proportion of responding cells, checked after every donor up to 80 donors (50,000 experiments per scenario). Each row is one scenario, grouped by what makes it hard; true share, the proportion of cells that respond in the simulated population. Supplementary Table 4 gives the settings of each scenario. Dashed line, the 95% probability guaranteed in theory (one-sided α = 0.05). **B**, Proportions of responding cells implied by 121 runs of five models that link cells across conditions (CellOT, scDRP, scPRAM and NDreamer, 30 runs each; CINEMA-OT, 1 run), for all blood cells of 20 Randolph donors (influenza vs mock). The top bars show bounds for these 20 donors. Left, the 30-gene interferon score. Right, the negative-control score. Numbers at right give the number of runs outside the range for each model and score. Shaded region, proportions that the data rule out; filled points, runs that fall there; open points, runs not ruled out. Jitter is for display only. **C**, Frequency of positive outputs after randomly dividing Kang control cells into two nearly equal groups within each donor and cell type. One group was labeled treated. Rows show the BoundCell lower bound, the same calculation without sampling correction, the fraction above the control 95th percentile, that fraction minus the corresponding control fraction and the MELD tutorial workflow. The first four rows summarize 16,000 evaluations. MELD used 640 runs per smoothing level. Dots indicate individual settings and filled diamonds the overall frequencies. Open diamonds show alternative smoothing levels for MELD.

A number of algorithms have been developed to map the responding cells from paired scRNA-seq data. Using BoundCell, we assessed whether their predicted proportions fall within the range allowed by the data (Fig. 5B). In an exploratory analysis, we checked 121 runs of CellOT^6^, scDRP^7^, scPRAM^8^, NDreamer^9^ and CINEMA-OT^10^ on 20 Randolph donors, with all blood cell types pooled. We used the interferon score from 30 genes that rose in monocytes after IFN-β stimulation in Kang et al.’s study^1^. With this score, at least 52% of cells responded on average across the 20 Randolph donors. In simulations with known answers and the cell numbers of these donors, BoundCell’s lower bound was never too high (Supplementary Fig. 5a). Only CellOT gave proportions below 52%, in 7 of its 30 runs (Fig. 5B, left).

The second score provided a negative control. Most of its genes were rarely detected in blood cells, and about 96% of treated cells scored zero. Because the score cannot be negative, a cell that scored zero under treatment could not have increased its score. Only about 4% of the sampled treated cells could therefore have responded. The proportion could be higher among all treated cells from these donors. BoundCell can also bound the proportion from above, by subtracting from one a lower bound on the proportion of cells whose score did not rise (Methods). Allowing for sampling uncertainty in both groups, this upper bound was 15.1%. All 30 CellOT runs and all 30 scDRP runs reported proportions above this upper bound (Fig. 5B, right). The results for scPRAM, NDreamer and CINEMA-OT fell within the bounds for both scores. The data were consistent with those proportions, although the bounds cannot tell us whether individual cells were correctly matched.

To see how often a method would report a response when nothing had changed, we randomly split the control cells from each Kang donor into two groups within each cell type and labeled one group treated (Fig. 5C). Since nothing changed between the two groups, the correct answer is no responding cells. We evaluated five scores in each of 3,200 splits, giving 16,000 evaluations.

A simple approach sets a threshold at the 95^th^ percentile of the control scores and counts the treated cells above it as responders. Because both groups came from the same pool, about 6% of the cells labeled treated also exceeded this line, and the count was positive in 95% of the 16,000 evaluations. A common refinement subtracts the proportion of control cells above the threshold. This removes the expected 5% but not the random difference between the two groups. The difference was still positive in 44% of evaluations. We also tested a workflow from the MELD^19^ tutorial, which estimates how likely each cell is to come from the treated sample. It gave a positive proportion in 22% of 640 runs at the default smoothing level, in 0.2% with more smoothing and in 85% with less. We recorded zero when fewer than three classes formed (Methods).

With the sampling correction, BoundCell reported a positive lower bound in just 1 of 16,000 evaluations (0.006%). Without it, the same calculation, which takes the measured cells at face value, gave a positive value in 99% of evaluations, because two groups of different cells rarely have identical score distributions. The sampling correction is therefore necessary for the guarantee. In simulated studies with known answers, including studies in which cells did respond, BoundCell’s claim never exceeded the true proportion (Supplementary Fig. 5b).

## Discussion

A central question in perturbation biology is whether a treatment affects most cells or only a minority. Methods such as MELD^19^ and CellOT^6^ have been developed to estimate which cells responded. These methods show which cell states shift, reconstruct counterfactual expression profiles and map heterogeneity within a population. They do not give a lower bound on the proportion of responding cells that holds without modeling assumptions, nor do they say how many donors are needed to support a claim about the broader population.

For the within-donor question, BoundCell computes the sharp lower bound on the proportion of responding cells directly from the observed score distributions, without assuming any correspondence between individual cells. For the population-level question, it accumulates evidence sequentially while treating each donor as a single independent observation until the data support the target claim.

In a series of tests using published datasets^11–13^, BoundCell confirmed that stronger claims required more donors (Fig. 2D). By contrast, beyond about 20 cells per donor and condition, more cells showed little effect (Fig. 4A). Redistributing a fixed sequencing budget toward more donors raised the guaranteed minimum substantially, while adding cells to a fixed donor set did not (Fig. 4A,B). The size of the shift also mattered: a shift of only 0.4 SD allowed a claim of no more than 15.9%, regardless of how much data was collected (Fig. 3A).

The stopping point was robust to the order in which donors were added, with no ordering requiring more than 11 donors for the ≥20% claim with each study’s main score (Fig. 2E). In random splits where nothing changed, common threshold-based methods reported spurious responses in up to 95% of experiments, compared with 0.006% for BoundCell (Fig. 5C). MELD, which scores each cell by its likelihood of belonging to the treated condition and applies a threshold to count responders, reported false positives in 22% of experiments under the same conditions.

BoundCell can guide the design of future studies. Before data collection, the researcher fixes a target claim (e.g. at least 20% of cells respond) and starts with the fewest donors at which it could be supported. During the study, the researcher checks after every donor and stops as soon as the claim is supported, or reports that the evidence was insufficient at the donor budget.

The choice of score is important. It must be fixed before examining the data, as a score selected or tuned on the same data invalidates the guarantee. A score derived from independent data, such as a published gene set or a signature trained on a separate cohort, satisfies this requirement. When several scores or cell types are of interest, the budget can be set by the claim that matters most, and each other claim is reported as supported or not at the donor where recruitment stopped. The error level is then divided among the claims. A claim supported earlier stays valid as recruitment continues, because the guarantee holds at every donor count.

Unlike model-based predictions, which can vary substantially with tuning choices, BoundCell’s guarantee depends only on the data and the pre-specified error level, so the same data, added in the same order, always give the same result. Because BoundCell requires only paired score distributions, it can be applied retrospectively to any published dataset that includes control and treated cells from the same donors, without re-sequencing or re-analysis of raw data. This makes it possible to revisit existing studies and ask what they can and cannot guarantee (Fig. 5B).

BoundCell extends a principle already established in differential expression analysis. Aggregating cells within each donor and using donors as the units of analysis has been suggested to avoid false discoveries in expression analysis^20,21^. BoundCell applies the same logic to response proportions. MELD^19^ answers which genes change or which cell states increase after treatment. Perturbation models predict how each cell would change^6–10^. BoundCell asks a different question: what proportion of cells the data guarantee responded, and whether a model’s answer falls within that range (Fig. 5B).

Whether BoundCell suits an experiment depends on two separate sets of conditions (Table 1). The first is whether the guarantee holds. Treated and control cells must be comparable samples of each donor’s cells. If treatment changes which cells survive or are captured, for example through cell death, the observed difference may reflect sampling rather than response, and no analysis of these cells alone can detect this (Supplementary Table 4). The second condition is whether the guarantee is informative. A weak treatment effect limits how much BoundCell can certify. When the treated and control means differ by only 0.4 SD, BoundCell can guarantee at most 15.9% responding, even though the true proportion may be anywhere from 61% to 100% (Supplementary Fig. 3a). By contrast, a method that pairs cells by rank would report about 99%, but that result depends on an assumption the data cannot verify. A low bound from BoundCell therefore does not mean few cells responded. It means the data cannot prove more without additional assumptions.

**Table 1.** When BoundCell gives a valid and informative guarantee.

| **Condition or situation** | **Effect on the guarantee** | **Rationale or example** |
|---|---|---|
| **a, Conditions for a valid guarantee** |  |  |
| Control and treated cells are comparable random samples from each donor, with the independence conditions specified in Methods | Required for validity | Treatment can change which cells survive or are captured. In simulations, selective capture caused the guarantee to fail (Supplementary Table 4) |
| The score is fixed in advance. Population claims also require a prespecified minimum increase δ | Required for validity | A score chosen or trained on the same data invalidates the guarantee. For the donors measured, δ can be chosen after inspecting the data, because the lower bounds hold for all values of δ at once (Methods) |
| For population claims, donors are independent draws from a stable population and their order does not depend on their outcomes | Required for population claims | Each donor contributes one observation. The claim applies to the population from which the donors were recruited |
| The error rate is allocated in advance across scores, directions and cell types | Required for validity | Stronger claims for the same score need no correction; several scores or cell types share the error rate (e.g. 0.025 each for two scores) |
| **b, Response patterns and designs** |  |  |
| Strong activation of a gene program in most cells | A high lower bound is possible | The three studies had median equivalent shifts of 3.2–4.2 SD (Supplementary Fig. 1). After 45 donors, population lower bounds ranged from 71.0% to 80.1% (Fig. 2A–C) |
| Strong activation in a subset of cells | The bound can approach the proportion in the responding subset | If 40% of cells rise by 4 SD, at most 38.2% can be guaranteed |
| Subtle but widespread change | The lower bound can be small even when many cells respond | With a mean rise of 0.4 SD, at most 15.9% can be guaranteed, although 61% to nearly 100% of cells respond in simulations (Supplementary Fig. 3a) |
| Some cells rise and others fall | Depends on the size of the changes | If half rise and half fall by 1 SD, the limit is 10.4% in each direction. At 3 SD the limit is 40.8% in each direction. |
| Few donors | Limits population claims only | In Kang, the lower bound was 63% on average across the 8 patients and 25% for the source population. With these cell counts, the population bound could reach at most 28.2% (Fig. 4C). |

By separating what the data guarantee from what models predict, and by making the cost of a population-level claim explicit in the number of donors required, BoundCell helps interpret what a paired single-cell study shows and plan how many donors the next one needs.

In b, the numerical examples without figure references assume normally distributed control scores and random assignment of cells to the stated shifts. The 28.2% limit for Kang applies specifically to BoundCell and the observed cell counts. Lower bounds are rounded down and upper limits up. SD, standard deviation of control scores across cells.

## Methods

### Claims and assumptions

We consider paired experiments in which each donor’s cells are randomly split into a control and a treated portion, processed in the same batch. Each cell is summarized by a score, such as the mean of log(1 + counts per 10,000) over a gene set. This score must be specified before examining the data. Selecting or tuning the score to maximize the observed difference between conditions in the same data would invalidate the statistical guarantees.

A cell responds if its score under treatment is strictly higher than its score under control would have been. Because each cell is measured only once, the pairing between control and treated cells is unobserved (Fig. 1A). For a donor *D*, draw a line at any score *t*. Let *F*_*D*_(*t)* be the fraction of its control cells that score at or below this line, and *G*_*D*_(*t)* the same fraction among its treated cells. The proportion of the donor’s cells that respond, *θ*_*D*_, depends on the unobserved pairing, and the data determine only a range for it. The lower bound of this range is

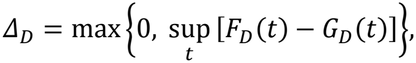

the largest gap between the fraction of treated cells and the fraction of control cells above any threshold *t*^4,5^. Some pairing attains this value, so no analysis can guarantee more without assumptions about the pairing.

Two variants of this definition are handled in the same way. A decrease is analyzed by reversing the sign of the score, which bounds the proportion of cells whose score fell; if both directions are tested, each uses α/2. A response can also be required to exceed a fixed amount δ. The sharp lower bound on the proportion of cells whose score rose by more than δ is

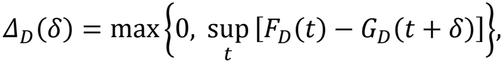

which BoundCell obtains by adding δ to every control score^5^. For the donors measured, the confidence bands described below hold at every threshold at once, so the bounds for all values of δ hold together, and δ may be chosen after seeing the whole curve. For the donor population, δ must be fixed before the analysis, like the score.

BoundCell gives lower bounds for two targets: the donor population and the donors measured. A claim about the donor population concerns *θ= E*(*θ*_*D*_), the expected proportion of responding cells in a donor drawn from the population. Each donor carries equal weight regardless of cell count. A claim about the donors measured concerns the average of *θ*_*D*_ over the donors in the study. In both cases, *θ*_*D*_ refers to all cells of the analyzed type in a donor, not only those captured. A claim “at least *q* of cells respond” is supported when the lower bound reaches *q*. A lower bound is valid at level *α* if it exceeds the true proportion with probability at most *α*. We used one-sided *α* = 0.05 and fixed *q* before each analysis (*q* = 20% unless stated otherwise).

The guarantees assume that donors are independent draws from a stable population, entered into the analysis in an order that does not depend on their outcomes. Within each condition, the cells measured from a donor must be an unbiased sample of its cells, and condition labels must be correct. No assumption is made about donor-to-donor heterogeneity or within-donor cell pairing.

### Guarantees for the donors measured

For a single donor, the plug-in bound 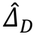 is obtained by replacing *F*_*D*_ and *G*_*D*_ by the empirical distribution functions 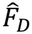 and 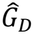 of the measured scores, with tied scores counted as not responding. It captures the pattern in the measured cells but ignores sampling error. To account for it, we widen each empirical distribution by a confidence band. For a sample of *c* cells, the band 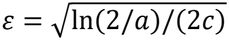 contains the true distribution function at every threshold with probability at least 1 − *a*^22,23^. Applying bands *ε*_0_ and *ε*_1_ for the control and treated cells, respectively, the bound for one donor is

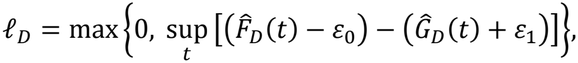

the plug-in bound under the least favorable distributions within the bands.

For a claim about *n* measured donors, we assign *a* = *α*/(2*n*) to each of the 2 *n* donor–condition pairs and report the average of *l*_*D*_ over the *n* donors. All 2*n* bands hold together with probability at least 1 − *α*, and then every *l*_*D*_ is at most that donor’s true proportion. The average is therefore a valid lower bound for these donors. Such a claim needs no minimum number of donors, but it does not extend to donors outside the study. An upper bound is obtained by subtracting from one a lower bound on the proportion of cells whose score did not rise (Supplementary Note 1).

### Guarantees for the donor population

For the population, BoundCell analyzes donors one at a time in recruitment order and compares each donor’s cells at 31 thresholds placed at its control quantiles. For a donor with *m* control and *n* treated cells, the threshold at level *j* (*j* = 1, … ,31) is the *k*_*j*_-th smallest control score *t*_*j*_, where *k*_*j*_= min{*m*, max(1, ⌈*j*(*m* + 1)/32⌉)}. The donor’s contrast at this level is

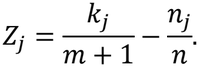

Here, *n*_*j*_ of the *n* treated cells score at most *t*_*j*_. *Z*_*j*_ lies between −1 and 1, and its expected value never exceeds the donor’s proportion of responding cells. A donor with cells only in one condition contributes *Z*_*j*_ = 0.

The first donor only provides a starting point. Before each subsequent donor *i* is analyzed, BoundCell uses only the preceding donors to select the level *J*_*i*_ with the largest summed contrast. It also sets a stake *c*_*i*_, which is 0.99 if that sum is positive and 0 otherwise. After *N* donors, the evidence (an e-value) against the statement “*θ* is at most *u*” is

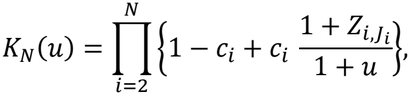

and the lower bound *L*_*N*_ is the largest *u* with *K*_*N*_(*u*) ≥ 1*/α*, or 0 if there is none^17,18^. If *θ* is at most *u*, each factor has an expected value of at most 1 given the earlier donors. By Ville’s inequality^16^, *K*_*N*_(*u*) then reaches 1*/α* at any point with probability at most *α*. The bound is therefore valid at every donor count at once: one can check after every donor or every batch and stop once *L*_*N*_ ≥ *q*, with no correction for repeated checks. In our analyses we fixed *q* and a budget of donors in advance, and stopped when the claim is supported or the budget is reached.

Because each factor is at most 1.99, BoundCell cannot support any positive claim with five or fewer donors and needs at least eight for “at least 20%”. With perfectly separated cells and 200 control cells per donor, it can first support “at least 50%” at 13 donors; these numbers depend slightly on the number of cells (Supplementary Table 2). Any analysis faces two further limits (Fig. 1B). With *N* donors, no valid bound for the population can exceed *α*^1/*N*^, because a study may by chance include no donor that fails to respond^14,15^. And if treatment shifts every cell’s score by *d* cell-to-cell SD, the data can show at most 2*Φ*(*d*/2) − 1 of cells responding, however many donors and cells are measured.

### Real-data replays

We reanalyzed four published studies with paired designs (Supplementary Table 3). From Randolph et al.^11^, we used CD4 T cells of 90 donors after influenza A virus or mock infection for 6 h. From Aquino et al.^12^, we used B cells of 222 donors after influenza A virus or no stimulation for 6 h, pooling the authors’ B-lineage subtypes. Soskic et al.^13^ cultured presorted naive CD4 T cells of 105 donors for 16 h with or without anti-CD3/anti-CD28 stimulation. Kang et al.^1^ split blood samples of 8 patients with systemic lupus erythematosus into an IFN-β-stimulated (6 h) and a control portion; we used B cells. We started from the processed count matrices and cell annotations released with each study and kept donors with cells in both conditions. Aquino’s monocytes were not analyzed, because their median number per donor fell from about 272 to 142 under stimulation, which violates unbiased capture.

Scores followed a rule set before the replays. The original authors must have analyzed the same response in the same cell type. The stimulus and time point had to match, the control had to be cultured for the same time, and the gene set had to come from outside the replayed data. For Randolph, Aquino and Kang, we used the MSigDB Hallmark interferon-α response^24^, which is part of the authors’ own interferon scores. For Soskic, the response the authors studied is T-cell activation, so we used the genes up-regulated in naive CD4 T cells after 16 h of TCR/CD28 stimulation in an independent bulk RNA-seq study^25^. Results with the interferon-α set are shown in Supplementary Fig. 2. A fifth study^26^ was excluded because its control was not cultured for the same time.

For each study, donors were added along a random recruitment order fixed in advance, with a check after every donor, the claim “at least 20%” and a budget of 45 donors. To see how much the result depends on the order, we repeated each replay along 330 orders of the same donor pool. These orders show sensitivity to the order, not independent replications. For Kang, the claim about the 8 patients follows the previous section, and for future patients we report the lowest bound over all 40,320 orders. For Fig. 4, we subsampled cells within donors, with settings given in Supplementary Note 2.

### Simulations

We simulated paired experiments with a known proportion of responding cells. In the scenarios of Fig. 3, each donor has a normally distributed baseline. Its control and treated scores are drawn independently from normal distributions with SD 1 around this baseline. Treatment adds the donor’s effect to every treated score, or adds 2 SD to a random 40% of treated cells. Scenarios differ in the size of the effect, the proportion of donors that do not respond or respond in reverse, cell-to-cell noise and the spread of baselines. The most that each scenario’s data could prove was computed exactly from its generating model. For Supplementary Fig. 3, the treated distribution was shifted by 0.4, 1 or 3.5 SD, and each cell’s control and treated scores were linked by a Gaussian copula with correlation ρ, which changes the true proportion of responding cells but not the data.

For Fig. 3A, we crossed four cell responses with four donor patterns. Cells either all rise by 1, 0.6 or 0.4 SD, or 40% of them rise by 2 SD. Donors respond alike; differ in cell-to-cell SD, drawn as exp(*Z*) with *Z* ∼ *N*(0, 0.5^2^); go down with probability 0.1; or do not respond with probability 0.2. All 16 combinations use a baseline SD of 0.3 and 200 cells per donor and condition. For each combination, we simulated 2,000 studies that could recruit up to 1,000 donors and were checked from the 8th donor on. We report the median number of donors at which the claim was first supported. These simulations were added for this figure and are exploratory. Nine of the combinations were part of an earlier confirmation run of 32 scenarios, whose design and acceptance criterion were fixed in advance. That run also varied the baseline SD (0.3 or 1) and the number of cells (200 or 1,000). For the nine shared combinations, the proportion of studies supported within 45 donors agreed with the confirmation run. The baseline SD and the number of cells changed this proportion by at most 5 percentage points (Supplementary Note 2). For Fig. 3B, we reanalyzed the stored experiments of the confirmation run with checks after batches of 1, 2, 5 or 10 donors following a first batch of 8.

To test the guarantee itself (Fig. 5A), we built 14 scenarios that push the bound toward or above the true proportion, and 3 scenarios that violate the assumptions (Supplementary Table 4). They include no rising cells, true proportions at the claim, different pairings of the same data, non-responding donors, ties, and uneven or empty samples. Each scenario had 50,000 experiments with up to 80 donors. An experiment failed if the bound exceeded the true proportion at any donor count. We required at least 95% of experiments without failure and report simultaneous Clopper–Pearson limits^15^. Further settings are given in Supplementary Note 2.

### Comparisons with other approaches

To compare BoundCell with common ways of counting responding cells (Fig. 5C), we created real data in which nothing changed. Within each Kang donor and cell type, control cells were split at random into two nearly equal groups, and one group was labeled treated. This gave 3,200 splits (8 donors, 4 cell types and 100 repeats), each assessed with 5 scores (16,000 evaluations). The threshold method counts treated cells above the 95th or 99th percentile of the donor’s control cells, and a variant subtracts the proportion of control cells above the same line. We also applied the thresholding workflow published with MELD^19^. It fits a three-component Gaussian mixture to each cell’s estimated likelihood of the treated label and counts the treated cells in the top class, recording zero when fewer than three classes form. A method reported a response when its proportion exceeded zero. Settings are given in Supplementary Note 2.

The model audit (Fig. 5B) used 121 saved runs of five methods that link cells across conditions. CellOT^6^, scDRP^7^, scPRAM^8^ and NDreamer^9^ each had 30 runs with different random seeds, and CINEMA-OT^10^ had one deterministic run. All runs used 20 Randolph donors with all blood cell types pooled, and every method saw both conditions of these donors. CellOT and scDRP predict a treated profile for each control cell; the other methods match observed control and treated cells. For each donor, the model-derived proportion is the weighted fraction of linked pairs in which the treated score is strictly higher than the control score. Donor proportions are then averaged with equal weights.

We compared each model-derived proportion with the range supported by the data for these donors (see “Guarantees for the donors measured”). We spent *α* = 0.04 over 120 bands (20 donors, 2 conditions and 3 scores) and kept the remaining 0.01 for descriptive analyses, where it was not used. This allocation was chosen after earlier results had been seen, so the audit is exploratory. The two scores were selected beforehand in CD14+ monocytes of 7 Kang donors: 30 genes with a consistent increase under IFN-β, and, as a negative control, 30 genes with almost no change.

### Statistics and reproducibility

All inference is one-sided at *α* = 0.05, with the donor as the independent unit. Every simulated experiment is reported, including failures. Lower bounds are rounded down and upper limits up at the precision shown; observed rates are rounded in the usual way. BoundCell’s population inference was developed on simulated data and fixed before it was applied to any real data shown here. All real-data analyses are retrospective reanalyses of published studies. The design and acceptance criteria of the confirmation run behind Fig. 3B and of Fig. 5A, and the validation in Supplementary Fig. 5a, were fixed before the simulations were run. All other analyses, including Fig. 3A, are exploratory.

For the literature survey (Supplementary Table 1), we searched PubMed and Europe PMC on 17 October 2026 and traced citations from five seed studies. We included peer-reviewed articles from 2016 onwards that measured primary human cells from at least two donors by single-cell transcriptomics, with stimulated cells and an unstimulated control from the same donor. Screening and data extraction were done by a large language model agent (Claude Opus 5.5) following written criteria. A blind re-extraction of 12 studies agreed on 116 of 120 fields.

Analyses used Python 3.13, NumPy 2.4 and SciPy 1.18, with fixed random seeds. Code is available as described under Code availability.

## Supporting information

Source Data (excluding controlled-access Aquino data)

## Data availability

This study reanalyzed published single-cell data; no new data were generated. Data from Randolph et al.^11^ are available from the Gene Expression Omnibus (GEO) under accession GSE162632, with processed inputs at Zenodo (https://doi.org/10.5281/zenodo.4273999). Data from Kang et al.^1^ are available from GEO under accession GSE96583. Processed single-cell data from Soskic et al.^13^ are available at https://trynkalab.sanger.ac.uk, and raw sequencing data are available under controlled access from the European Genome-phenome Archive under accession EGAD00001008197. Data from Aquino et al.^12^ are available under controlled access from the Institut Pasteur data repository OWEY (https://doi.org/10.48802/owey.e4qn-9190). Because they are personal data protected under the EU General Data Protection Regulation, access requires approval by the Data Access Committee and is granted for academic research on the variability of human immune responses; requests are made through the repository. We obtained access to the processed data through this procedure and do not redistribute them. The T-cell activation signature is from Supplementary Data 2 of Cano-Gamez et al.^25^, and the interferon-α gene set is from MSigDB^24^. Source data are provided with this paper, except for values from the Aquino et al. data, which are under controlled access.

## Code availability

BoundCell is implemented in Python (package boundcell, version 0.2.0) and is available at https://github.com/wgzgithub/BoundCell under the BSD 3-Clause License; the release used here is archived at Zenodo (https://doi.org/10.5281/zenodo.25390757). The code that produced all analyses and figures is archived at Zenodo (https://doi.org/10.5281/zenodo.25390762).

## Acknowledgements

This work was supported by institutional funding from Cedars-Sinai Medical Center.

## Author contributions

G.-H.N. and K.J.W. conceived the study and revised the manuscript. G.W. carried out the study and wrote the manuscript. Y.Z. collected the data. J.J.L. and P.C.M. contributed to the mathematical derivations and the validation of the results.

