## Supplementary Information for "How many donors does a single-cell perturbation study need? Guaranteed bounds on responding cell proportions"

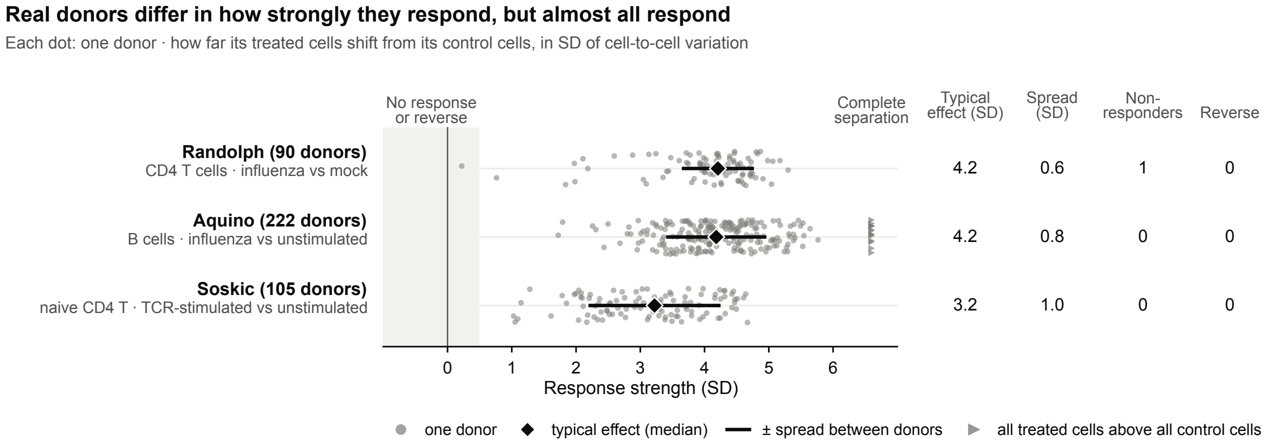


**Supplementary Fig. 1 | Differences between donors: how real donors respond**

Response strength of each donor in the three studies of Fig. 2 (same donors, cells and scores): how far the donor's treated cells are shifted from its control cells, in s.d. of the cell-to-cell variation. The largest share of the donor's cells shown to rise (the one-sided Kolmogorov–Smirnov distance) is converted into the shift between two normal distributions that shows the same share; values do not allow for cell sampling. Diamonds, median over donors (typical effect); bars, ± interquartile range/1.35 (spread). Grey band, shifts below 0.5 s.d., where fewer than about 20% of cells are shown to rise (non-responders), or below 0 (reverse). Triangles, 14 Aquino donors whose treated cells all scored above all of their control cells.

Source Data number the donors within each study; original donor IDs are not given. Per-donor values for Aquino, whose data are under controlled access, are not included; the summary for each study is.

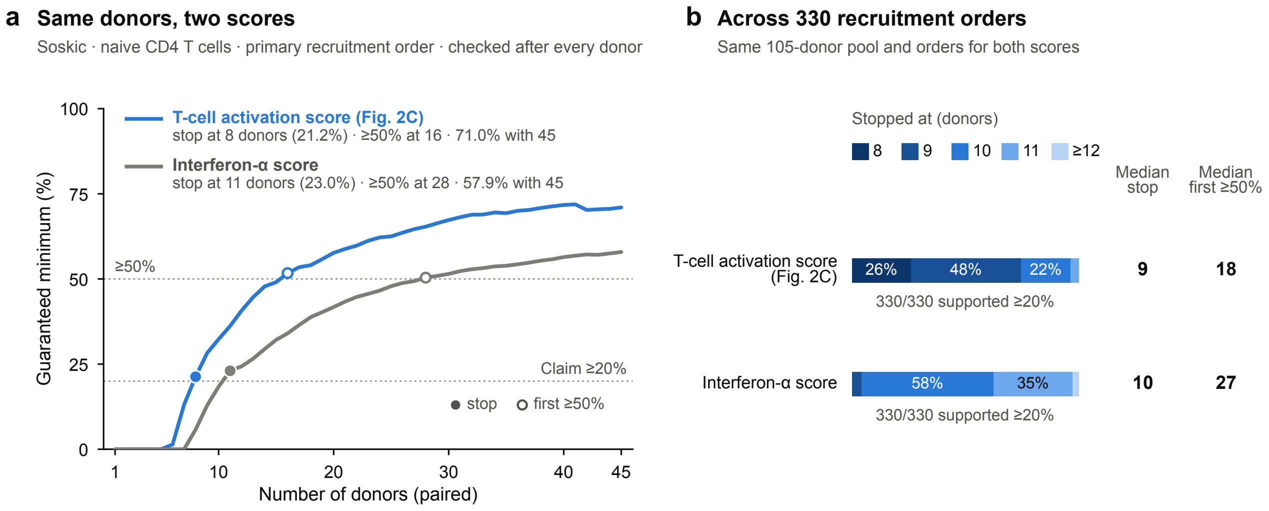


**Supplementary Fig. 2 | Soskic with the interferon-α score, next to the T-cell activation score**

Both scores use the same 105 donors (naive CD4 T cells stimulated with anti-CD3/anti-CD28 for 16 h, or left unstimulated) and the rule of Fig. 2C: the claim that at least 20% of cells respond, checked after every donor, one-sided $\alpha = 0.05$.

**a**, Guaranteed minimum for the population along the primary recruitment order. Filled points, the stop; open points, the first donor count that supported at least 50%.

**b**, Results over 330 recruitment orders. Bars, share of orders that stopped at each donor count; right, medians of the stop and of the first donor count that supported at least 50%.

The interferon-α score (MSigDB Hallmark) was used first. The response studied by the authors is T-cell activation, so the score was replaced by an external activation signature under the score-choice rule of Fig. 2. This was decided after the interferon result was known and before any expression value of the new signature was read.

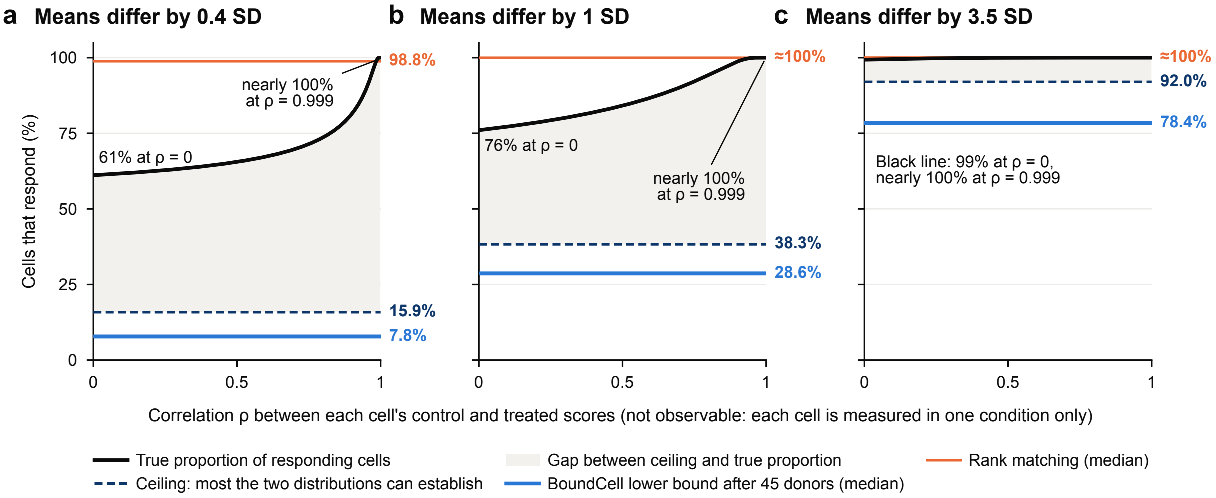


**Supplementary Fig. 3 | Dependence between control and treated scores**

Simulated paired studies in which each donor's control and treated scores are normal with SD 1 and means that differ by 0.4 (**a**), 1 (**b**) or 3.5 SD (**c**). Donor baselines vary with SD 0.3. The two potential scores of each cell are joined by a Gaussian copula with correlation $\rho$ from 0 to 0.999, which leaves both distributions unchanged. With $\rho < 1$, cells rise by different amounts and some fall. Each cell is measured in one condition only, so the observed data have the same distribution at every $\rho$. Each study has 45 donors and 200 cells per donor per condition; 1,000 studies were simulated per shift.

Black line, true proportion of responding cells, $\Phi(d/\sqrt{(2(1 - \rho))})$ for a mean difference of $d$ SD. Dashed line, the ceiling: the largest proportion that the two distributions alone can establish, $2\Phi(d/2) - 1$, which another pairing of the same distributions attains (Supplementary Note 1). The ceilings in **a** and **b** equal those of the 0.4 SD and 1 SD settings in Fig. 3A; a shift of 3.5 SD lies within the range of median equivalent shifts in the three published studies (Supplementary Fig. 1). Gray area, gap between the ceiling and the true proportion. Blue line, median BoundCell lower bound for the donor population after 45 donors (one-sided $\alpha = 0.05$); light blue band, 10th–90th percentiles across studies. Orange line, rank matching: within each donor, the lowest control score is paired with the lowest treated score, the second lowest with the second lowest, and so on, and the proportion of pairs in which the treated score is higher is averaged over donors (median across studies). Both calculations use only the observed scores, so the blue and orange lines do not change with $\rho$. Lower bounds are rounded down and ceilings up.

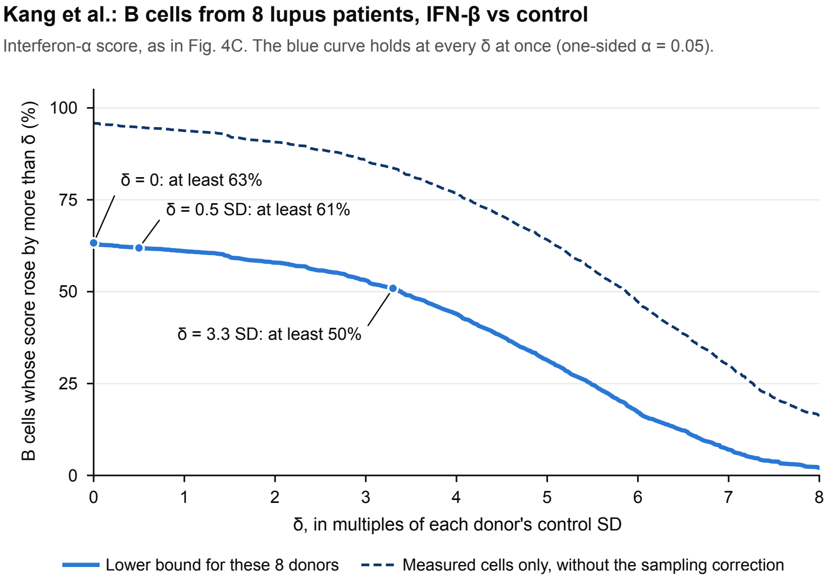



**Supplementary Fig. 4 | Lower bound for a rise larger than $\delta$ in the Kang example**

B cells from 8 patients with systemic lupus erythematosus (Kang et al.), each sample split into IFN-β-stimulated and control portions for 6 h, scored with the interferon-α gene set as in Fig. 4C. A cell counts as responding when its score rose by more than $\delta$. For each donor, $\delta$ is expressed in multiples of the sample SD of that donor's control scores, from 0 to 8 in steps of 0.01. Blue line, the lower bound for these 8 donors: each donor's lower bound for a rise larger than $\delta$, computed with confidence bands at $\alpha/16$ for each donor and condition, averaged over the 8 donors with equal weight. The bands do not depend on $\delta$, so all points of the curve hold together with probability at least 0.95 (one-sided $\alpha = 0.05$), and $\delta$ can be chosen after inspecting the curve (Supplementary Note 1). Dashed line, the same calculation on the measured cells without the sampling correction; it is not a guarantee. Points: $\delta = 0$, at least 63% (as in Fig. 4C); $\delta = 0.5$ SD, at least 61%; $\delta = 3.3$ SD, at least 50%. The curve concerns only the donors measured; a claim about the donor population requires $\delta$ to be fixed before the analysis. Lower bounds are rounded down. Source Data give each donor's curve.

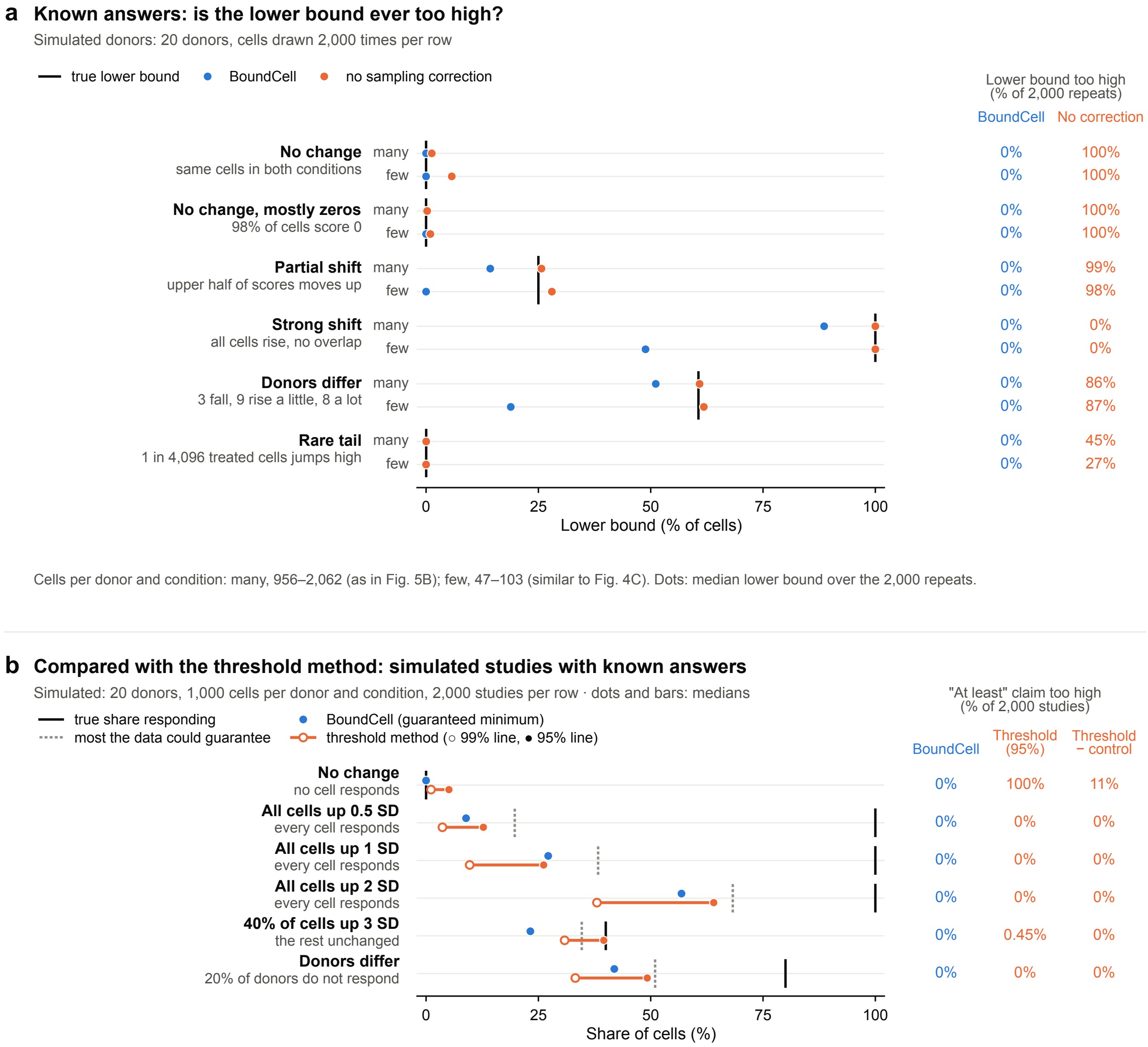


**Supplementary Fig. 5 | Claims about the donors measured need a sampling correction**

Before computing the bound, BoundCell widens each donor's control and treated score distributions by a confidence band, the sampling correction (Methods). A response is a strict increase of the score.

**a**, Simulations with known answers for the construction of Fig. 5B: six response patterns in 20 donors with the cell numbers of the Fig. 5B donors (many) or one twentieth of them (few); cells drawn 2,000 times per row. Ticks, the lower bound calculated from the known distributions; dots, median lower bound with (blue) and without (orange) the sampling correction; right, share of draws in which the lower bound exceeded the one calculated from the known distributions.

**b**, Simulated studies with known answers: 20 donors, 1,000 cells per donor and condition, 2,000 studies per row. Black ticks, the true share of responding cells; dotted ticks, the most the data could guarantee with unlimited cells (Fig. 1B); blue, BoundCell's guaranteed minimum for these 20 donors; orange, the share of treated cells above the 99% (open) or 95% (filled) line of the control cells. Points are medians. Right, share of studies whose "at least" claim exceeded the true share. For BoundCell the claim is its guaranteed minimum; for the 95% line and for that share minus the control share, it is the one-sided 95% lower confidence limit of the mean across donors. Results with 200 cells per donor and condition are in the Source Data.

Panel a is the pre-specified validation of the construction used in Fig. 5B; panel b is exploratory.

**Supplementary Table 1 | Published single-cell studies with paired stimulation of primary cells from human donors**

**Search**: a systematic search of PubMed and Europe PMC on 17 October 2026 (title and abstract terms for single-cell transcriptomics, ex vivo or in vitro stimulation, and human donors), plus forward and backward citation tracing from five seed studies (Kang 2018, Randolph 2021, Soskic 2022, Oelen 2022, Aquino 2023). This gave 2,957 unique records. Of these, 196 were read in full and 87 met all criteria. Each row is one study.

**Criteria**:

- peer-reviewed article published from 2016 onwards;
- primary human cells from at least two donors;
- stimulation with an unstimulated control from the same donor (paired design);
- single-cell transcriptomic readout.

**Columns**:

- **Paired donors**: the largest paired comparison in the study; 10 studies did not state it.
- **Reports a share of responding cells**: "yes, explicit" means the share of cells in a responding or activated state; "yes, related measure" means the share of cells in a response-associated cluster or expressing a response gene. These categories are our definitions, not the authors'.
- **Last column**: the strongest claim about the population that any analysis could support for certain with that many paired donors, $0.05^{(1/N)}$ (Fig. 1B).

**Summary**:

- Among the 77 studies stating the number, the median was 3 paired donors (interquartile range 2–6).
- 54 of these studies (70%) used 4 or fewer donors. With 4 or fewer, no analysis could support "at least half of the cells respond" for the population.
- 47 studies reported a share of cells in a response-associated state, 9 of them explicitly. The share came from a score or gene threshold (22) or a cluster or cell state (22).
- 2 studies gave an uncertainty across donors.
- In 9 studies, the unstimulated control was not cultured alongside the stimulated cells.

**Most studies addressed other questions**, such as differential expression, cell states or genetic effects on the response. The table describes what each design could support. It does not judge whether a study's own conclusions were justified.

**Limitations**:

- Screening and extraction were done by an AI agent following written criteria. A blind re-extraction of 12 studies agreed on 116 of 120 fields.
- Only two databases were searched.
- Borderline cases were not checked twice.
- Donor numbers use the largest comparison in each study, so the last column is an upper value.

| Study | Journal | DOI | Cells | Stimulation | Control cultured alongside | Paired donors | Cells per donor and condition (as reported) | Reports a share of responding cells | How the share was obtained | Uncertainty given | Where reported | Main questions of the study | Most a population claim can support with these donors (any analysis, %) |
| --- | --- | --- | --- | --- | --- | --- | --- | --- | --- | --- | --- | --- | --- |
| Szabo PA et al. 2019 | Nature communications | 10.1038/s41467-019-12464-3 | CD3+ T cells from lung, lung-draining lymph node and bone marrow of 2 deceased organ donors; blood T cells from 2 healthy volunteers | anti-CD3/anti-CD28 (Human CD3/CD28 T Cell Activator) vs media alone | yes | 2 | not reported | no | — | — | — | cell states; differential expression; trajectories; cell-type composition; clinical association | 23 |

| Study | Journal | DOI | Cells | Stimulation | Control cultured alongside | Paired donors | Cells per donor and condition (as reported) | Reports a share of responding cells | How the share was obtained | Uncertainty given | Where reported | Main questions of the study | Most a population claim can support with these donors (any analysis, %) |
|---|---|---|---|---|---|---|---|---|---|---|---|---|---|
| Marquina-Sanchez B et al. 2020 | Genome biology | 10.1186/s13059-020-02006-2 | Intact primary human pancreatic islets (IIDP / Tebu-bio donors), dissociated after treatment | artemether 10 uM; GABA 100 uM; FoxO inhibitor AS1842856 1 uM; DMSO control | yes | 2 | not reported | yes, related measure | threshold on a score or gene | P value only | Results para 34 | differential expression; method development; cell states | 23 |
| Fischer DS et al. 2021 | Nature communications | 10.1038/s41467-021-24730-4 | Cryopreserved PBMC from severely ill COVID-19 ICU patients; CD4 and CD8 T cells flow-sorted after culture | SARS-CoV-2 spike protein peptide mix (PepTivator, 0.6 nmol) | yes | 2 | not reported | yes, explicit | cluster or cell state | none | Results para 14 (Par11) | differential expression; cell states; trajectories; cell–cell signalling; method development | 23 |
| Hatton CF et al. 2021 | Nature communications | 10.1038/s41467-021-27318-0 | Primary human nasal epithelial cells from adult donors, expanded and differentiated at air-liquid interface; 6 donors established, scRNA-seq on 2 | SARS-CoV-2 infection (MOI 0.1, BetaCoV/England/2/2020) | yes | 2 | not reported | yes, related measure | threshold on a score or gene | none | Results para 13 (Par9) | differential expression; regulatory networks; cell-type composition | 23 |
| Huo Y et al. 2021 | BMC genomics | 10.1186/s12864-021-07435-2 | Commercial frozen healthy PBMC (HemaCare) co-cultured with B-ALL cell lines RS4;11 or SUP-B15; plus B-ALL patient PBMC/BMMC (Proteogenex) | blinatumomab 0.1 ng/mL (cell-line model); blinatumomab 10 ng/mL (patient model) | yes | 2 | 2240 | yes, explicit | cluster or cell state | P value only | Results para 20 (Par50) | differential expression; cell states; cell-type composition; trajectories; cell–cell signalling | 23 |
| Wendisch D et al. 2021 | Cell | 10.1016/j.cell.2021.11.033 | FACS-sorted classical (CD14+CD16-) monocytes from PBMC of healthy donors (fresh blood or buffy coats) | SARS-CoV-2 (MOI 5); 3p-hpRNA (RIG-I/MDA5 agonist); R848 (TLR7/8 agonist) | yes | 2 | not reported | no | — | — | — | differential expression; cell states; cell–cell signalling; clinical association | 23 |
| Copic D et al. 2022 | Pharmaceutics | 10.3390/pharmaceutics14081600 | Heparinized whole blood from healthy male donors, red cells lysed before scRNA-seq | PBMCsec (secretome of gamma-irradiated PBMCs), 12.5 units/mL | yes | 2 | 6626 | no | — | — | — | differential expression; cell-type composition | 23 |
| Kazmierski J et al. 2022 | Molecular systems biology | 10.15252/msb.202210961 | PBMC from healthy donors | SARS-CoV-2; SARS-CoV | yes | 2 | not reported | yes, related measure | threshold on a score or gene | none | Results para 47 | differential expression; trajectories | 23 |
| Rosendal E et al. 2022 | mBio | 10.1128/mbio.00892-22 | Primary human bronchial epithelial cells (HBECs) from donors, differentiated 21 d at air-liquid interface | SARS-CoV-2 infection vs mock | yes | 2 | not reported | no | — | — | — | differential expression; genetic effects (eQTL); cell-type composition; other | 23 |
| Copic D et al. 2023 | Cells | 10.3390/cells12030382 | heparinized whole blood from two age-matched male healthy donors (red cells lysed before loading) | ATG (Grafalon) 100 ug/mL; rabbit isotype control 100 ug/mL | yes | 2 | not reported | yes, related measure | threshold on a score or gene | interval across donors | Results para 29 | differential expression; cell-type composition; cell–cell signalling | 23 |

| Study | Journal | DOI | Cells | Stimulation | Control cultured alongside | Paired donors | Cells per donor and condition (as reported) | Reports a share of responding cells | How the share was obtained | Uncertainty given | Where reported | Main questions of the study | Most a population claim can support with these donors (any analysis, %) |
|---|---|---|---|---|---|---|---|---|---|---|---|---|---|
| Dong G et al. 2023 | Clinical and translational medicine | 10.1002/ctm2.1175 | Healthy donor CD34+ cells (MACS-selected) from cord blood (CB) and mobilised peripheral blood (mPB) | SCF 100 ng/ml + TPO 100 ng/ml + Flt3-L 100 ng/ml in SCGM medium (ex vivo culture) | no | 2 | 2887 | no | — | — | — | differential expression; cell-type composition; trajectories; method development | 23 |
| Read JF et al. 2023 | Frontiers in immunology | 10.3389/fimmu.2023.1275937 | Matched cryopreserved cord blood mononuclear cells (birth) and 5-year PBMC from two donors of the Childhood Asthma Study cohort | LPS 1 ng/mL; Poly(I:C) 50 ug/mL | yes | 2 | 4826.7000 | no | — | — | — | differential expression; trajectories; regulatory networks; cell–cell signalling | 23 |
| Costa B et al. 2024 | Nature communications | 10.1038/s41467-024-45614-3 | Blood CD14+ monocytes from healthy donors differentiated 5 days to moDCs (GM-CSF+IL-4) | HCMV TB40/E-UL122/123-mNeonGreen, MOI 6 (two virus preparations) | yes | 2 | not reported | yes, related measure | threshold on a score or gene | none | Results para 13 | cell states; differential expression; other | 23 |
| Grenko CM et al. 2024 | Diabetologia | 10.1007/s00125-024-06214-4 | Human pancreatic islets from two cadaveric donors (Prodo Laboratories) | high glucose 15.0 mmol/l vs low glucose 2.8 mmol/l | yes | 2 | not reported | no | — | — | — | differential expression; genetic effects (eQTL); trajectories; other | 23 |
| Park HJ et al. 2024 | EBioMedicine | 10.1016/j.ebiom.2024.105114 | PBMCs from COVID-19 mRNA-vaccinated healthy adults; FACS-sorted memory CD4+ T cell subsets (OX40/4-1BB gated) | SARS-CoV-2 spike overlapping peptides; influenza virus lysate; CMV lysate; each with anti-CD28/49d vs no antigen control | yes | 2 | not reported | yes, related measure | other | P value only | Results para 29 (p0100) | differential expression; cell states; cell–cell signalling; clinical association | 23 |
| Friedrich VD et al. 2025 | Frontiers in immunology | 10.3389/fimmu.2025.1603716 | PBMCs from 2 healthy adult human donors (also 2 cynomolgus monkeys, analysed in parallel) | anti-CD3 (10 ng/mL human) + anti-CD28 (95 ng/mL) | no | 2 | not reported | yes, related measure | cluster or cell state | other | Results para 28 | differential expression; cell-type composition; method development; cell–cell signalling; cell states | 23 |
| Lee C et al. 2025 | Frontiers in immunology | 10.3389/fimmu.2025.1523984 | Human small intestinal organoids (enteroids) derived from biopsies of non-IBD controls and Crohn's disease patients | Recombinant human IFN-gamma (0-100 ng/mL tested in other assays; scRNA-seq concentration not reported) | unclear | 2 | not reported | no | — | — | — | differential expression; cell-type composition; clinical association; other | 23 |
| Mehanna N et al. 2025 | Scientific reports | 10.1038/s41598-025-98367-4 | Sorted NK, gamma-delta T, MAIT and iNKT cells from PBMCs of two healthy donors (cryopreserved) | Mtb whole-cell lysate (with IL-2); IL-2 alone (resting) | yes | 2 | not reported | yes, related measure | threshold on a score or gene | none | Results para 39 (Par21); Fig. 7J legend (para 36) | differential expression; cell states; clinical association | 23 |

| Study | Journal | DOI | Cells | Stimulation | Control cultured alongside | Paired donors | Cells per donor and condition (as reported) | Reports a share of responding cells | How the share was obtained | Uncertainty given | Where reported | Main questions of the study | Most a population claim can support with these donors (any analysis, %) |
| --- | --- | --- | --- | --- | --- | --- | --- | --- | --- | --- | --- | --- | --- |
| Vaineau R et al. 2025 | JCI insight | 10.1172/jci.insight.188724 | Frozen whole-cell suspensions from pediatric tonsils (healthy children undergoing tonsillectomy) | anti-CD3/CD28 beads (scRNA-seq); flow arm also +IL-1beta and +Anakinra | yes | 2 | not reported | yes, related measure | threshold on a score or gene | P value only | Results para 24 | differential expression; cell states; trajectories; clinical association | 23 |
| Saraç H et al. 2026 | Frontiers in immunology | 10.3389/fimmu.2026.1509926 | Primary human CD8+ (scRNA-seq) and CD4+ T cells isolated from PBMC of healthy donor leukocyte cones (NHSBT) | Repeated soluble anti-CD3/anti-CD28 (ImmunoCult) x6 every 48-72 h plus IL-2 (Tex); Single stimulation then rest in IL-2 (Ts control); Endpoint ImmunoCult re-stimulation of Tex and Ts in parallel | yes | 2 | not reported | yes, related measure | cluster or cell state | none | Results para 42 | cell states; trajectories; differential expression; cell-type composition | 23 |
| Martin-Gayo E et al. 2018 | Genome biology | 10.1186/s13059-017-1385-x | PBMCs from HIV-1 elite controllers; sorted CD14-CD11c-hi HLA-DR+ myeloid DCs after exposure | VSV-G pseudotyped HIV-1 vs media control | yes | 3 | 53 | yes, explicit | cluster or cell state | P value only | Results para 13 (Par9) | cell states; differential expression; method development; clinical association; regulatory networks | 37 |
| Zhou L et al. 2020 | Frontiers in cell and developmental biology | 10.3389/fcell.2020.00384 | PBMCs from three healthy donors; CD3+CD1d-PBS57 tetramer+ NKT cells sorted after treatment | PMA/ionomycin; vehicle | yes | 3 | 2353 | no | — | — | — | cell states; differential expression | 37 |
| Bai Z et al. 2021 | Journal for immunotherapy of cancer | 10.1136/jitc-2020-002328 | Cryopreserved manufactured CD19 4-1BB CAR T cells (CTL019) from one healthy donor and two ALL patients (CR, NR) | 3T3-CD19 coculture (1:1); 3T3-MESO coculture (control); unstimulated baseline | yes | 3 | not reported | yes, explicit | cluster or cell state | none | Results para 43 | differential expression; cell states; clinical association | 37 |
| Good CR et al. 2021 | Cell | 10.1016/j.cell.2021.11.016 | Healthy normal-donor PBMC-derived CD4/CD8 T cells transduced with mesothelin CAR (M5CAR) | Continuous antigen exposure: repeated co-culture with AsPC-1 mesothelin-expressing tumour cell line | no | 3 | not reported | yes, related measure | threshold on a score or gene | none | Results para 30 | differential expression; cell states; regulatory networks; trajectories | 37 |
| Lyu M et al. 2021 | Frontiers in immunology | 10.3389/fimmu.2021.779961 | Cryopreserved PBMC from three CMV IgG-positive healthy donors | CMV pp65 peptide pool (1.2 nmol/ml per peptide) with anti-CD28 and anti-CD40 | yes | 3 | not reported | yes, related measure | threshold on a score or gene | none | Discussion para 32 | differential expression; cell states; cell-type composition; other | 37 |
| Saikia M et al. 2021 | JCI insight | 10.1172/jci.insight.141851 | Human islets from Integrated Islet Distribution Program, 3 healthy male donors | liraglutide 100 nM; saline (control) | yes | 3 | not reported | yes, related measure | cluster or cell state | none | Results para 26 | differential expression; cell states; method development | 37 |

| Study | Journal | DOI | Cells | Stimulation | Control cultured alongside | Paired donors | Cells per donor and condition (as reported) | Reports a share of responding cells | How the share was obtained | Uncertainty given | Where reported | Main questions of the study | Most a population claim can support with these donors (any analysis, %) |
|---|---|---|---|---|---|---|---|---|---|---|---|---|---|
| Ghanem MH et al. 2022 | Frontiers in immunology | 10.3389/fimmu.2022.814627 | Primary human pDCs isolated from PBMC of 3 genotyped female donors (GaP registry) | influenza H1N1 (A/PR/8/34) | no | 3 | not reported | yes, explicit | cluster or cell state | none | Discussion para 48 | cell states; differential expression; other | 37 |
| Lak S et al. 2022 | Molecular therapy. Methods & clinical development | 10.1016/j.omtm.2022.09.016 | PBMC from HLA-A0201 volunteer donors; day-28 sorted LMP2 multimer-positive CD8+ T cells | anti-PD-L1 + anti-TIM3 (delayed double blockade, DDB) during LMP2 peptide-DC antigen expansion | yes | 3 | not reported | no | — | — | — | differential expression; other | 37 |
| Yoon JS et al. 2022 | Diabetologia | 10.1007/s00125-022-05718-1 | Primary human islets from 3 healthy male donors (R253, R282, R317) | 2.8 mmol/l glucose (Low); high glucose + 40 mmol/l KCl (Positive); high glucose + KCl + 5 mmol/l EGTA (Negative) | yes | 3 | 7628 | no | — | — | — | differential expression; cell states | 37 |
| Chang JJ et al. 2024 | iScience | 10.1016/j.isci.2024.110009 | Biobanked primary human nasal turbinate epithelial cells, differentiated at ALI (3 adults 26-32 y, 3 children 12-14 y) | SARS-CoV-2 ancestral (WT/VIC01); SARS-CoV-2 Alpha (VIC17991); mock-infected control | unclear | 3 | not reported | yes, related measure | threshold on a score or gene | none | Fig. 2 legend, panel C (para 24) | differential expression; cell states; cell-type composition; trajectories | 37 |
| Sasaki M et al. 2024 | Cellular and molecular gastroenterology and hepatology | 10.1016/j.jcmgh.2024.01.025 | Patient-derived esophageal epithelial organoids from 3 non-EoE pediatric biopsy donors | IL13 | yes | 3 | not reported | yes, related measure | threshold on a score or gene | none | Results para 19 | differential expression; cell states; trajectories | 37 |
| Stancill JS et al. 2024 | Function (Oxford, England) | 10.1093/function/zqae015 | Cadaveric non-diabetic human islets (Prodo Laboratories), dispersed to single cells | IL-1beta; IFN-gamma; IL-1beta+IFN-gamma; IL-1beta+IFN-gamma+NMMA; NMMA | unclear | 3 | not reported | yes, related measure | threshold on a score or gene | none | Results para 16 | differential expression; cell states | 37 |
| Chandrasegaran P et al. 2025 | Frontiers in immunology | 10.3389/fimmu.2025.1582645 | Freshly isolated PBMCs from healthy adult Toxoplasma-seronegative donors | Toxoplasma gondii RH tachyzoites, MOI 1 | yes | 3 | 3219 | no | — | — | — | differential expression; cell states; cell-type composition; trajectories | 37 |
| Larsen MC et al. 2025 | Regenerative therapy | 10.1016/j.reth.2025.11.004 | Cultured primary human salivary gland MSCs from labial biopsies, clinically healthy controls | IFNg 60 ng/mL; TNFa 10 ng/mL; IFNg + TNFa; vehicle (control) | yes | 3 | not reported | no | — | — | — | differential expression; other | 37 |
| Balzasch BM et al. 2026 | Oncoimmunology | 10.1080/2162402x.2026.2633012 | CD14+ monocytes from buffy coats of healthy donors, co-cultured with patient-derived CRC organoids (PDO19, PDO30) | Co-culture with PDO19; Co-culture with PDO30; LPS 100 ng/ml + IFN-g 100 ng/ml 24 h; IL-4 20 ng/ml 24 h | yes | 3 | not reported | yes, related measure | cluster or cell state | none | Results para 45 | differential expression; cell states; cell–cell signalling; regulatory networks | 37 |

| Study | Journal | DOI | Cells | Stimulation | Control cultured alongside | Paired donors | Cells per donor and condition (as reported) | Reports a share of responding cells | How the share was obtained | Uncertainty given | Where reported | Main questions of the study | Most a population claim can support with these donors (any analysis, %) |
|---|---|---|---|---|---|---|---|---|---|---|---|---|---|
| Pinot L et al. 2026 | Frontiers in immunology | 10.3389/fimmu.2026.1722590 | PBMC from healthy donor blood; TCRgd+ sorted cells | zoledronate + IL-2 + IL-15, serum-free or 5% human AB serum | no | 3 | 393 | yes, related measure | threshold on a score or gene | P value only | Results para 38 | differential expression; trajectories; cell states; other | 37 |
| Press KD et al. 2026 | PLoS pathogens | 10.1371/journal.ppat.1013565 | Cryopreserved human spleen cells (organ donors, malaria-naive) cultured as immune organoids; Vd2+ T cells enriched by sorting before scRNA/TCR-seq; PBMC from 1 additional donor as reference | P. falciparum-infected red blood cells (iRBC); uninfected RBC (uRBC) control | yes | 3 | not reported | no | — | — | — | differential expression; cell states; cell-type composition; trajectories | 37 |
| Qiu L et al. 2026 | mSphere | 10.1128/msphere.00758-25 | Colonoid monolayers from healthy adult colon biopsy-derived enteroid lines (3 donors), differentiated 4 days | EAEC strain 042, MOI 10 | yes | 3 | 6559 | no | — | — | — | differential expression; cell-type composition; cell–cell signalling; trajectories | 37 |
| Thompson MN et al. 2026 | Physiological genomics | 10.1152/physiolgenomics.00094.2026 | Colonoids (organoids) generated from colonic biopsies of healthy individuals; dissociated to single cells | EspP serine protease (10 ug/mL) | yes | 3 | not reported | yes, related measure | threshold on a score or gene | other | Results para 28 | differential expression; cell states; cell-type composition | 37 |
| Cano-Gamez K et al. 2020 | Nature communications | 10.1038/s41467-020-15543-y | Naive and memory CD4+ T cells isolated from PBMC of healthy males | anti-CD3/anti-CD28 beads (Th0); Th2 cytokine cocktail; Th17 cytokine cocktail; iTreg cytokine cocktail; Th1 cocktail and IFN-beta (bulk assays only) | yes | 4 | not reported | no | — | — | — | differential expression; cell states; trajectories | 48 |
| Kim A et al. 2020 | Hepatology communications | 10.1002/hep4.1563 | Cryopreserved PBMCs from 4 alcohol-associated hepatitis patients and 4 age-matched healthy controls | LPS 100 pg/mL | yes | 4 | not reported | no | — | — | — | differential expression; cell states; cell-type composition; clinical association; regulatory networks | 48 |
| Bonser LR et al. 2022 | American journal of respiratory cell and molecular biology | 10.1165/rcmb.2021-0364oc | Primary human bronchial epithelial cells (HBECs) cultured at air-liquid interface; scRNA-seq on cultures from 4 of the 6 donors used for bulk RNA-seq (14 donors in total in study) | IL-13 (10 ng/ml) | yes | 4 | not reported | no | — | — | — | differential expression; cell states | 48 |

| Study | Journal | DOI | Cells | Stimulation | Control cultured alongside | Paired donors | Cells per donor and condition (as reported) | Reports a share of responding cells | How the share was obtained | Uncertainty given | Where reported | Main questions of the study | Most a population claim can support with these donors (any analysis, %) |
|---|---|---|---|---|---|---|---|---|---|---|---|---|---|
| Hara T et al. 2022 | Cellular and molecular gastroenterology and hepatology | 10.1016/j.jcmgh.2022.01.018 | Primary patient-derived 3D esophageal organoids (biopsies from 4 non-EoE control patients) | IL13 10 ng/mL | yes | 4 | not reported | no | — | — | — | differential expression; cell-type composition; cell states | 48 |
| He M et al. 2022 | Journal for immunotherapy of cancer | 10.1136/jitc-2021-004268 | Dissociated patient tumour digests (2 melanoma metastases, 1 colorectal liver metastasis, 1 lung adenocarcinoma); FACS CD45+CD3- cells | TL8-506 + IFN-gamma; TL8-506 + Poly(I:C) | unclear | 4 | not reported | yes, related measure | cluster or cell state | none | Results para 47 | differential expression; cell states; trajectories | 48 |
| Leclercq G et al. 2022 | Oncoimmunology | 10.1080/2162402x.2022.2039432 | Fresh human whole blood from healthy volunteers; total leukocytes after RBC depletion | CD20 T-cell bispecific antibody (CD20-TCB, 0.2 ug/mL) | yes | 4 | not reported | yes, related measure | threshold on a score or gene | none | Results para 31 | differential expression; cell states | 48 |
| Natoli M et al. 2022 | Journal for immunotherapy of cancer | 10.1136/jitc-2022-005548 | Patient-derived tumour single-cell suspensions (resections/pleural effusion); scRNA-seq on CD45+ sorted cells from 4 responsive solid tumour samples | PD1-TIM3 bispecific antibody; PD1-LAG3 bispecific antibody; anti-PD-1 (modified pembrolizumab); DP47 non-targeting isotype control | yes | 4 | 7968 | no | — | — | — | differential expression; cell-type composition; cell–cell signalling; trajectories | 48 |
| Decano JL et al. 2023 | Circulation | 10.1161/circulationaha.123.064794 | Primary human monocyte-derived macrophages from PBMC of apparently healthy donors | IFNg 10 ng/mL; PBS control; BI-2536 10 uM plus IFNg (experiment 2) | yes | 4 | not reported | yes, related measure | cluster or cell state | none | Results para 47 | cell states; differential expression; other | 48 |
| Koh KD et al. 2023 | Cell genomics | 10.1016/j.xgen.2022.100229 | Primary human bronchial epithelial cells (HBECs) differentiated at air-liquid interface from lung donors | IL-13 (10 ng/mL, final 7 d); IFN-alpha (10 ng/mL, final 1 d); IL-17 (10 ng/mL, final 7 d); IFN-alpha + IL-13 | yes | 4 | 500 | no | — | — | — | differential expression; regulatory networks; cell-type composition; other | 48 |
| Lee JH et al. 2023 | Genomics & informatics | 10.5808/gi.23009 | Enriched T cells from PBMC of four healthy donors | PMA/ionomycin; anti-CD3/CD28 Dynabeads | yes | 4 | 2998 | yes, related measure | cluster or cell state | none | Discussion para 30 | differential expression; cell states; cell-type composition; trajectories | 48 |
| Sayitoglu EC et al. 2024 | Leukemia | 10.1038/s41375-024-02255-1 | Cryopreserved primary AML patient samples (pediatric/adult) and healthy-donor CD4IL10 T cells | Co-culture with engineered CD4IL10 cytotoxic T cells (1:1) | no | 4 | not reported | yes, related measure | cluster or cell state | none | Fig. 1 legend (para 14/15, panel G) | differential expression; cell states; cell–cell signalling; clinical association | 48 |

| Study | Journal | DOI | Cells | Stimulation | Control cultured alongside | Paired donors | Cells per donor and condition (as reported) | Reports a share of responding cells | How the share was obtained | Uncertainty given | Where reported | Main questions of the study | Most a population claim can support with these donors (any analysis, %) |
|---|---|---|---|---|---|---|---|---|---|---|---|---|---|
| Simakou T et al. 2025 | Discovery immunology | 10.1093/discim/kyaf012 | CD14 monocytes/PBMCs from healthy donors (cultured with M-CSF); also ATCC primary bronchial epithelial cells from one donor in ALI culture | SARS-CoV-2 (10,000 pfu); PROS1 (200 ng/mL); SARS-CoV-2 + PROS1 | yes | 4 | not reported | no | — | — | — | differential expression; cell states; cell-type composition; cell–cell signalling | 48 |
| Katko A et al. 2026 | Cell reports | 10.1016/j.celrep.2026.117103 | Human blood CD4+ T cells (leukocyte reduction filters, de-identified male donors; partially depleted of naive/TCM) | anti-CD3/CD28 beads | yes | 4 | 4116 | no | — | — | — | regulatory networks; differential expression; cell states; trajectories; genetic effects (eQTL) | 48 |
| Stephanou A et al. 2026 | Human immunology | 10.1016/j.humimm.2026.111687 | Ficoll-isolated PBMCs from 4 healthy volunteers | PHA; PHA + BTP2; PHA + CM4620; BTP2 alone; CM4620 alone | yes | 4 | not reported | no | — | — | — | differential expression; cell-type composition | 48 |
| Szabo PA et al. 2026 | Nature immunology | 10.1038/s41590-026-02535-1 | Negatively selected T cells from blood, lymphoid and mucosal tissues of infant (2-9 months) and adult (40-63 years) deceased organ donors | anti-CD3/CD28 (ImmunoCult), 16 h | yes | 4 | not reported | yes, related measure | trajectory | none | Results para 21 (Par15) | differential expression; regulatory networks; cell states; trajectories; cell-type composition | 48 |
| Adelus ML et al. 2024 | eLife | 10.7554/elife.91729 | Primary human aortic endothelial cells isolated from heart-transplant donor aortic trimmings, passages 3-6 | IL1B 10 ng/ml; TGFB2 10 ng/ml; siRNA knockdown of ERG (siERG vs scrambled siRNA); IL1B 1 ng/ml 6 h (donors 7-8, not used downstream) | yes | 5 | not reported | yes, related measure | cluster or cell state | P value only | Abstract (para 1) | cell states; differential expression; regulatory networks; genetic effects (eQTL); cell-type composition | 55 |
| Welsh EJ et al. 2025 | Frontiers in immunology | 10.3389/fimmu.2025.1727524 | PBMC from healthy donor blood (volunteers) | IL-36 gamma 50 ng/ml (endotoxin-free) vs PBS | yes | 5 | not reported | yes, related measure | threshold on a score or gene | P value only | Results para 34 | differential expression; regulatory networks; clinical association; trajectories | 55 |
| de Vries DH et al. 2020 | PLoS pathogens | 10.1371/journal.ppat.1008408 | Cryopreserved PBMC from 6 Lifelines Deep individuals | heat-killed Candida albicans blastoconidia | yes | 6 | 1257 | no | — | — | — | differential expression; genetic effects (eQTL); cell–cell signalling | 61 |
| Xu T et al. 2024 | Frontiers in cellular and infection microbiology | 10.3389/fcimb.2024.1452124 | Primary human dental pulp stem cells (passage 4-5) from impacted third molars of 6 healthy subjects aged 18-23, mixed before stimulation | Candida albicans (MOI 1:1); Streptococcus mutans (MOI 1:1); medium only (Ctrl) | yes | 6 | not reported | yes, explicit | cluster or cell state | none | Results para 28 | cell states; cell-type composition; differential expression | 61 |

| Study | Journal | DOI | Cells | Stimulation | Control cultured alongside | Paired donors | Cells per donor and condition (as reported) | Reports a share of responding cells | How the share was obtained | Uncertainty given | Where reported | Main questions of the study | Most a population claim can support with these donors (any analysis, %) |
|---|---|---|---|---|---|---|---|---|---|---|---|---|---|
| Berg K et al. 2026 | Science advances | 10.1126/sciadv.aed4499 | Primary human tracheobronchial airway epithelial cells, differentiated at air-liquid interface, six adult donors | RSV-A long strain, GFP reporter virus (infected GFP+ and bystander GFP- cells sorted) vs mock (conditioned medium) | yes | 6 | not reported | yes, related measure | threshold on a score or gene | none | Results para 33 | differential expression; cell states; cell-type composition; regulatory networks | 61 |
| Wood O et al. 2026 | Genome medicine | 10.1186/s13073-026-01721-y | PBMC from healthy donor leukocyte cones (NHSBT) | anti-CD3; TGF-b1; IL-1b; IL-4; TNF-a; IL-2; IL-10; IFN-a; LPS; CytoStim; B cell stimulator cells + IL-21 | yes | 6 | not reported | no | — | — | — | differential expression; cell-type composition; cell–cell signalling; regulatory networks; clinical association | 61 |
| Rannikko JH et al. 2024 | Cancer immunology research | 10.1158/2326-6066.cir-23-0350 | Frozen ovarian cancer ascites cells from patients (DECIDER project) | bexmarilimab (anti-Clever-1) 10 ug; IgG4 isotype control | yes | 7 | not reported | yes, related measure | threshold on a score or gene | interval across donors | Results para 39 | differential expression; cell states; cell-type composition; clinical association | 66 |
| Kang HM et al. 2018 | Nature biotechnology | 10.1038/nbt.4042 | Cryopreserved PBMCs from 8 lupus patients | recombinant IFN-beta 100 U/mL | yes | 8 | 1519 | no | — | — | — | differential expression; genetic effects (eQTL); method development; cell-type composition | 69 |
| O'Neill MB et al. 2021 | Frontiers in immunology | 10.3389/fimmu.2021.768189 | CD14+ selected monocytes from cryopreserved PBMCs of 8 EVOIMMUNOPOP donors (4 African, 4 European ancestry) | IAV A/USSR/90/1977 H1N1, MOI 1; mock infection (non-infected) | yes | 8 | not reported | yes, related measure | threshold on a score or gene | other | Results para 11 | differential expression; cell states; regulatory networks; cell-type composition | 69 |
| Corvino D et al. 2025 | European journal of immunology | 10.1002/eji.202451371 | CD8+ tumour-infiltrating lymphocytes from fresh primary tumours of 8 treatment-naive HPV-negative oral cavity SCC patients | anti-CD3/CD28 beads; unstimulated control | yes | 8 | 729 | yes, explicit | cluster or cell state | none | Results para 20 | cell states; differential expression; cell-type composition | 69 |
| Benavides S et al. 2026 | Cell genomics | 10.1016/j.xgen.2026.101330 | PBMCs and neutrophils isolated from whole blood of 8 healthy donors (4 male, 4 female, aged 19-28) | cortisol 100 nM; norepinephrine 10 nM; vehicle (0.0001% DMSO) | yes | 8 | 2588 | yes, related measure | threshold on a score or gene | P value only | Results para 64 | differential expression; cell-type composition; clinical association | 69 |
| Szaffich S et al. 2026 | Frontiers in systems biology | 10.3389/fsysb.2026.1897043 | Cryopreserved PBMCs from 3 healthy donors and 6 HPV-16+ HNSCC patients (baseline), HLA-DR+ enriched before scRNA-seq | HB-201 (LCMV-based vector), MOI 1; HB-202 (PICV-based vector), MOI 1; mock infection | yes | 9 | 2829 | yes, related measure | threshold on a score or gene | other | Fig. 3 legend (para 29) | differential expression; cell-type composition; other | 72 |

| Study | Journal | DOI | Cells | Stimulation | Control cultured alongside | Paired donors | Cells per donor and condition (as reported) | Reports a share of responding cells | How the share was obtained | Uncertainty given | Where reported | Main questions of the study | Most a population claim can support with these donors (any analysis, %) |
|---|---|---|---|---|---|---|---|---|---|---|---|---|---|
| Lawlor N et al. 2021 | Frontiers in immunology | 10.3389/fimmu.2021.636720 | PBMC from 10 healthy young donors (5 men, 5 women; 21-32 y) | LPS 10 ng/ml; anti-CD3/CD28 2 ug/ml each; medium alone (baseline) | yes | 10 | 546 | yes, related measure | cluster or cell state | other | Results para 23 (NK cells) | differential expression; cell states; cell-type composition; trajectories; method development | 75 |
| Kim H et al. 2023 | Clinical cancer research : an official journal of the American Association for Cancer Research | 10.1158/1078-0432.ccr-23-1248 | Live single-cell suspensions from fresh ER+/HER2- breast tumours (n=10) and reduction-mammoplasty normal breast (n=2) | 4-OH tamoxifen 10 umol/L | yes | 10 | 3294 | yes, explicit | cluster or cell state | none | Results para 64 | differential expression; cell states; clinical association; cell-type composition | 75 |
| Cava-Cami B et al. 2025 | Molecular human reproduction | 10.1093/molehr/gaaf001 | Human immature cumulus-oocyte complexes from 14 oocyte donors; single oocytes (GV, MII) sequenced individually, cumulus cells as bulk (>=50 cells) | pro-cumulin (GDF9:BMP15 heterodimer) during CAPA step; pro-cumulin during CAPA and IVM steps; no pro-cumulin control | yes | 10 | 2.4000 | no | — | — | — | differential expression | 75 |
| Oakes JM et al. 2026 | Communications medicine | 10.1038/s43856-026-01586-7 | Human PBMC collected day 7 post-influenza vaccination (12 older, 12 younger adults), cryopreserved | inactivated influenza virus A/Brisbane/02/2018; inactivated influenza virus A/Kansas/14/2017 | yes | 24 | not reported | yes, explicit | cluster or cell state | other | Results para 40 | cell-type composition; differential expression; cell–cell signalling; clinical association | 89 |
| Xu Z et al. 2026 | Nature communications | 10.1038/s41467-026-71383-2 | Peripheral blood pan-T cells (MACSxpress) from 25 healthy donors aged 18-35; first 7 cultured fresh, remaining 18 cryopreserved then thawed | anti-CD3/CD28/CD2 activator + IL-1B + IL-23 (base condition, no PGE2); base + PGE2; base + TGF-B (7 donors only); base + PGE2 + TGF-B (7 donors only) | yes | 25 | 3012 | no | — | — | — | differential expression; genetic effects (eQTL); cell-type composition; regulatory networks; cell states | 89 |
| Zhang Z et al. 2025 | Nature communications | 10.1038/s41467-025-61192-4 | PBMCs from 38 healthy 300BCG-cohort volunteers, sampled before and 3 months after BCG vaccination | LPS 10 ng/mL; RPMI medium (control) | yes | 38 | 1226 | no | — | — | — | genetic effects (eQTL); differential expression; regulatory networks | 93 |
| Kumasaka N et al. 2023 | Nature genetics | 10.1038/s41588-023-01421-y | Primary dermal fibroblasts (HipSci resource) from healthy individuals | Poly(I:C) (transfected); IFN-beta | unclear | 68 | not reported | no | — | — | — | genetic effects (eQTL); method development; trajectories; differential expression | 96 |

| Study | Journal | DOI | Cells | Stimulation | Control cultured alongside | Paired donors | Cells per donor and condition (as reported) | Reports a share of responding cells | How the share was obtained | Uncertainty given | Where reported | Main questions of the study | Most a population claim can support with these donors (any analysis, %) |
| --- | --- | --- | --- | --- | --- | --- | --- | --- | --- | --- | --- | --- | --- |
| Randolph HE et al. 2021 | Science (New York, N.Y.) | 10.1126/science.abg0928 | PBMCs from 90 males of varying European/African genetic ancestry | Influenza A virus H1N1 Cal/04/09, MOI 0.5; mock | yes | 90 | 1306 | no | — | — | — | differential expression; genetic effects (eQTL); clinical association | 97 |
| Oelen R et al. 2022 | Nature communications | 10.1038/s41467-022-30893-5 | Cryopreserved PBMC from 120 Lifelines cohort individuals (Northern Netherlands) | C. albicans (heat-killed); M. tuberculosis (heat-killed); P. aeruginosa (heat-killed) | no | 104 | 1226 | no | — | — | — | differential expression; genetic effects (eQTL); regulatory networks | 98 |
| Soskic B et al. 2022 | Nature genetics | 10.1038/s41588-022-01066-3 | Naive and memory CD4+ T cells sorted/enriched from PBMCs of healthy British-ancestry donors | anti-CD3/anti-CD28 Dynabeads (1:2 beads-to-cells) | yes | 106 | not reported | no | — | — | — | genetic effects (eQTL); cell states; trajectories; regulatory networks; differential expression | 98 |
| Aquino Y et al. 2023 | Nature | 10.1038/s41586-023-06422-9 | Cryopreserved PBMCs from healthy SARS-CoV-2-naive donors (EVOIMMUNOPOP African/European descent, Hong Kong East Asian) | SARS-CoV-2 (ancestral strain, MOI 1); influenza A virus (H1N1 PR/8/1934, MOI 1); mock (R10 medium, non-stimulated) | yes | 222 | 1573 | no | — | — | — | differential expression; genetic effects (eQTL); cell-type composition; clinical association | 99 |
| Zarinsefat A et al. 2020 | Frontiers in genetics | 10.3389/fgene.2020.610682 | Cryopreserved PBMCs from 15 kidney-transplant recipients with subclinical rejection (8 control arm, 7 tocilizumab arm), sampled at baseline, 3, 6, 12 months | soluble anti-CD3 (5 ug/mL) + anti-CD28 (10 ug/mL), 24 h | yes | not reported | not reported | yes, related measure | cluster or cell state | none | Results para 20 | differential expression; cell-type composition; trajectories; clinical association | |
| Aschenbrenner D et al. 2021 | Gut | 10.1136/gutjnl-2020-321731 | MACS-sorted CD14+ monocytes from healthy donors (PBMC) | LPS; LPS + anti-IL-10R blocking antibody; unstimulated | unclear | not reported | not reported | yes, related measure | cluster or cell state | none | Fig. 2 legend (para 28) | differential expression; cell states; regulatory networks; clinical association | |
| Kartha VK et al. 2022 | Cell genomics | 10.1016/j.xgen.2022.100166 | Cryopreserved human PBMCs from healthy donors (AllCells); bead-enriched CD4, CD8, CD14, CD19, CD56 cells used only as pairing reference | LPS 20 ng/mL; PMA 50 ng/mL + ionomycin 250 ng/mL; IFN-gamma 20 ng/mL; each +/- Golgi inhibitor (6 h) | yes | not reported | not reported | no | — | — | — | regulatory networks; method development; cell-type composition; differential expression | |

| Study | Journal | DOI | Cells | Stimulation | Control cultured alongside | Paired donors | Cells per donor and condition (as reported) | Reports a share of responding cells | How the share was obtained | Uncertainty given | Where reported | Main questions of the study | Most a population claim can support with these donors (any analysis, %) |
|---|---|---|---|---|---|---|---|---|---|---|---|---|---|
| Grigorieva O et al. 2023 | Biomedicines | 10.3390/biomedicines11030840 | Primary human adipose-derived MSCs (passages 2-4) from subcutaneous adipose tissue of four healthy donors | TGFb-1 5 ng/mL on decellularized fibroblast ECM (profibrotic); adipogenic induction medium (dexamethasone, insulin, indomethacin, IBMX) | yes | not reported | not reported | yes, related measure | cluster or cell state | none | Discussion para 49 | differential expression; cell states | |
| Herrera-De La Mata S et al. 2023 | Med (New York, N.Y.) | 10.1016/j.medj.2023.09.003 | Cryopreserved bronchoalveolar lavage cells from patients with mild (n=14) and severe (n=16) asthma; sorted CD4+ T cells | PMA 20 nM + ionomycin 1 uM, 2 h, ex vivo | no | not reported | not reported | yes, related measure | threshold on a score or gene | none | Results para 24 | differential expression; cell states; cell-type composition; clinical association | |
| Johnson CS et al. 2024 | Blood | 10.1182/blood.2023021426 | Sorted LT-HSCs from pooled single-sex cord blood (EXPER_CB) and mobilized peripheral blood from healthy male donors (GT_mPB) | ex vivo cytokine culture (EXPER or GT medium); palbociclib (CDK4/6 inhibitor, 200 nM) vs untreated | unclear | not reported | not reported | no | — | — | — | differential expression; trajectories; cell states | |
| Li H et al. 2024 | STAR protocols | 10.1016/j.xpro.2024.103409 | PBMC-derived CD4 T cells (MACS-enriched, >95% purity) from healthy adult donors | Dynabeads anti-CD3/CD28, 18 h | unclear | not reported | not reported | no | — | — | — | differential expression; cell states; cell-type composition; trajectories; method development | |
| Funasaki S et al. 2025 | STAR protocols | 10.1016/j.xpro.2024.103326 | Pooled primary HUVEC lot ('more than ten independent' umbilical vein donors pooled), cultured in EGM-2 | VEGF-A 20 ng/mL | no | not reported | not reported | no | — | — | — | differential expression; cell states; method development | |
| Werner A et al. 2025 | Nature immunology | 10.1038/s41590-025-02285-6 | Hysterectomy-derived female genital tract tissues (endometrium, endocervix, ectocervix); mixed-cell suspensions enriched for innate immune cells | HIV-1 BaL, MOI 0.5 | yes | not reported | not reported | yes, related measure | other | P value only | Fig. 7 legend (para 69) | differential expression; cell states; cell-type composition; clinical association | |
| Ong W et al. 2026 | iScience | 10.1016/j.isci.2026.116736 | Primary human blood DCs (lineage-depleted PBMC, CD1c+ DCs analysed) from healthy donors in Singapore | RSV (MOI 5); Influenza A/PR/8/34 (20 ng/ml) | unclear | not reported | not reported | no | — | — | — | differential expression; cell states; regulatory networks | |

#### Supplementary Table 2 | Minimum number of donors for a claim about responding cells

The smallest number of independent donors at which a claim "at least $q$ of cells respond" about the donor population (donors weighted equally; strict increase, $\delta = 0$) can be supported, at one-sided $\alpha = 0.05$ or $0.01$. All columns assume perfect data: every cell responds and every donor's cells are measured perfectly.

- **Any analysis, paired**: each donor's cells are split across both conditions. No valid analysis can support the claim for certain with fewer donors; the limit is the smallest $n$ with $q^n \leq \alpha$, that is $n \geq \ln \alpha / \ln q$ (limit 1 in Fig. 1B). With perfect data this limit can be attained.
- **BoundCell, earliest stop**: the first donor count at which the paired inference of Figs. 2–4 can support the claim when checking after every donor. The first donor only initialises the evidence; each further donor multiplies it by at most $f = 0.01 + 0.99 (1 + X)/(1 + q)$, where $X$ is the largest contrast one donor can show (65/67 with 200 control cells). The claim is supported once the evidence reaches $1/\alpha$. The main value is for 200 cells per donor and condition. Because the score lines sit at fixed quantile levels of the control cells (multiples of 1/32), $X$, and with it the earliest stop, varies slightly with the number of control cells; where it varies between 100 and 5,000 cells per donor and condition, the range is given in brackets (Supplementary Note 1). With very few cells per donor the earliest stop is higher (Supplementary Note 2).
- **Reading**: every number is a necessary condition, not a sample-size recommendation. Real data need more donors when responses are partial or donors differ (Figs. 2 and 3), and a claim above the most the data can guarantee cannot be supported with any number of donors (limit 2 in Fig. 1B).
- **Why BoundCell needs more donors than any analysis**: reaching the any-analysis limit requires spending most of the error budget on the all-or-nothing, perfectly separated case. BoundCell does not assume such data, works when responses are partial and donors differ, and keeps its guarantee at whichever donor the experiment stops.

| Claim: at least … of cells respond | $\alpha = 0.05$: any analysis, paired | $\alpha = 0.05$: BoundCell, earliest stop | $\alpha = 0.01$: any analysis, paired | $\alpha = 0.01$: BoundCell, earliest stop |
| --- | --- | --- | --- | --- |
| 10% | 2 | 7 | 2 | 9 |
| 20% | 2 | 8 | 3 | 11 |
| 30% | 3 | 9 | 4 | 13 |
| 40% | 4 | 10 | 6 | 15 |
| 50% | 5 | 13 (12–13) | 7 | 19 (18–19) |
| 60% | 6 | 16 | 10 | 24 (23–24) |
| 70% | 9 | 22 | 13 | 33 (32–33) |
| 80% | 14 | 35 (34–35) | 21 | 53 (51–53) |
| 90% | 29 | 85 (78–87) | 44 | 130 (120–132) |

#### Supplementary Table 3 | Real-data cases with paired donors and their score cards

Every real-data case with paired donors (each donor's cells split into control and treated portions) analysed for this paper: the response the original study analysed, the score used here, whether the score matches that response (score-choice rule), the result and where it is reported.

- **Score-choice rule**: a real-data case enters the main analyses only if the original study analysed the same treatment-induced response program in the same cell type, with the same stimulus and time point, and the control is time-matched. The gene set must come from outside the replayed data. Method demonstrations that ask what happens for any fixed score, such as the model audit of Fig. 5B, are exempt but state where the score comes from.
- **Results**: for Randolph, Aquino and Soskic, the claim is that at least 20% of cells show a strict increase ($\delta = 0$), checked after every donor at one-sided $\alpha = 0.05$, on the primary recruitment order and across 330 orders (Fig. 2). For Kang, the bounds are after all 8 donors (Fig. 4C).
- **Scores**: each score is the equal-weight mean of log(1 + counts per 10,000) over its gene set. Where the authors' own score combined the Hallmark interferon-α and -γ sets, the replay uses the interferon-α set only.
- The table covers designs with donors as independent units.

| Case | Original study | Donors and design | Cells and contrast | Response the original study analysed | Score used here | Score matches the analysed response | Result | Reported in | Notes |
|---|---|---|---|---|---|---|---|---|---|
| Randolph | Randolph et al. 2021, Science | 90 donors, paired | CD4 T cells; influenza A virus vs mock, 6 h | Interferon response score by cell type (Hallmark interferon-α and -γ sets) | MSigDB Hallmark interferon-α response, 95 genes (subset of the authors' score) | Yes | ≥20% at 8 donors (23.4%); ≥50% at 14; 79.5% with 45 donors; 330 orders: stop at 8–10 donors (median 8) | Fig. 2A, D, E; Fig. 4A, B | Fig. 5B uses all Randolph PBMCs for the model audit, a method demonstration with fixed scores |
| Aquino | Aquino et al. 2023, Nature | 222 donors, paired | B cells (author-annotated B lineage); influenza A virus vs non-stimulated, 6 h | ISG activity in five immune lineages including B cells (union of Hallmark interferon-α and -γ sets without inflammatory-response genes, 174 genes) | MSigDB Hallmark interferon-α response, 94 of 95 genes (C1S absent; subset of the authors' set) | Yes | ≥20% at 8 donors (25.8%); ≥50% at 14; 80.1% with 45 donors; 330 orders: stop at 8–9 donors (median 8) | Fig. 2B, D, E; Fig. 4A, B | Monocytes not analysed: their median number per donor fell from about 272 to 142 under influenza, violating unbiased capture |
| Soskic (activation) | Soskic et al. 2022, Nature Genetics | 105 donors, paired | Presorted naive CD4 T cells; anti-CD3/anti-CD28 vs unstimulated, 16 h | T-cell activation after TCR/CD28 stimulation | External activation signature: Cano-Gamez et al. 2020, "TN stim 16h", log2 fold change > 1 and FDR < 0.05; 3,007 of 3,143 genes mapped one-to-one | Yes | ≥20% at 8 donors (21.2%); ≥50% at 16; 71.0% with 45 donors; 330 orders: stop at 8–11 donors (median 9) | Fig. 2C, D, E; Fig. 4A, B; Supp. Fig. 2 | The 3 source donors of the signature may belong to the 105-donor pool (not verifiable). Chosen after the interferon result was known, before any value of the new signature was read |
| Soskic (interferon-α) | Soskic et al. 2022, Nature Genetics | 105 donors, paired | Presorted naive CD4 T cells; anti-CD3/anti-CD28 vs unstimulated, 16 h | T-cell activation (the authors also reported an interferon/antiviral co-expression module) | MSigDB Hallmark interferon-α response | No: secondary response to TCR stimulation | ≥20% at 11 donors (23.0%); ≥50% at 28; 57.9% with 45 donors; 330 orders: stop at 9–12 donors (median 10) | Supp. Fig. 2 | First score used for this study; replaced under the score-choice rule |
| Kang | Kang et al. 2018, Nature Biotechnology | 8 patients with systemic lupus erythematosus, paired | B cells, 32–495 per donor and condition; IFN-β vs control, 6 h | Cell-type-specific responses to IFN-β | MSigDB Hallmark interferon-α response | Yes | These 8 donors: at least 63%; future donors: at least 25% (limit for 8 donors: 28.2%) | Fig. 4C | "Future donors" means future patients from the same population |
| Oelen | Oelen et al. 2022, Nature Communications (1M-scBloodNL) | 72 donors (10x v2), paired | Monocytes; Pseudomonas aeruginosa, 3 h, vs unstimulated | Pathway enrichment after pathogen stimulation; per-cell scores shown only at 24 h | Hallmark interferon-α and TNF-α signalling via NF-κB scores computed; not reported | No; and the unstimulated control was not cultured for the same time | Not reported: any difference mixes stimulation with culture time | Not used (Methods) | Excluded because the unstimulated control was not cultured for the same time |

#### Supplementary Table 4 | Scenarios used to test the guarantee (Fig. 5A)

Each scenario defines a population of donors by the latent pair of control and treated scores of every cell, so the true share of responding cells (strict increase, $\delta = 0$) is known. Notation: 0→1, the cell rises; 0→0, stays low; 1→1, stays high (already high before treatment); 1→0, falls.

- **Experiments**: each experiment draws donors from the population, with 20 cells per donor and condition unless stated, and applies the paired inference of Figs. 2–4 after every donor, up to 80 donors. The guarantee fails if the reported minimum exceeds the true share after any donor. Each scenario has 50,000 experiments.
- **Fig. 5A row**: the 14 scenarios that satisfy the method's assumptions, grouped as in Fig. 5A.
- **Assumption violated**: S12 measures a donor's two conditions with correlated noise; S13 repeats each latent cell 10 times (clonal cells); S17 captures only low-scoring control cells and only high-scoring treated cells (selective capture). The guarantee is not claimed for these scenarios. S17 failed in every experiment, as expected; S12 and S13 did not fail in these simulations.
- **Upper limit of failure rate**: a one-sided Clopper–Pearson upper confidence limit, Bonferroni-adjusted over all 1,956 validity results of the validation run (overall level 0.025).
- These scenarios differ from those of Fig. 3. There, every claim was true and the question was how many donors it takes; here the scenarios were built to push the reported minimum above the truth.

| Scenario | Fig. 5A row | What the scenario does | Donors and latent cell pairs | True share | Cells per donor and condition | Experiments | Failures (any donor up to 80) | Guarantee held | Upper limit of failure rate |
| --- | --- | --- | --- | --- | --- | --- | --- | --- | --- |
| S01 | No cell rises | every cell keeps its score: half low, half high (latent pairs 0→0 and 1→1) | all donors: 50% 0→0, 50% 1→1 | 0% | 20 | 50,000 | 0 | 100.00% | 0.023% |
| S02 | Same data, different pairing | half the cells rise and half fall (0→1, 1→0); measured cells identical to S01 | all donors: 50% 0→1, 50% 1→0 | 50% | 20 | 50,000 | 0 | 100.00% | 0.023% |
| S03 | No cell rises | no cell rises: half the donors fall (V), a quarter stay low (N), a quarter stay high (R) | 25% of donors: 100% 0→0; 25% of donors: 100% 1→1; 50% of donors: 100% 1→0 | 0% | 20 | 50,000 | 0 | 100.00% | 0.023% |
| S04 | True share at the claim, 19–21% | 19% of cells rise (0→1), the rest stay low, in every donor | all donors: 19% 0→1, 81% 0→0 | 19% | 20 | 50,000 | 0 | 100.00% | 0.023% |
| S05 | True share at the claim, 19–21% | 20% of cells rise, the rest stay low, in every donor | all donors: 20% 0→1, 80% 0→0 | 20% | 20 | 50,000 | 0 | 100.00% | 0.023% |
| S06 | True share at the claim, 19–21% | 21% of cells rise, the rest stay low, in every donor | all donors: 21% 0→1, 79% 0→0 | 21% | 20 | 50,000 | 0 | 100.00% | 0.023% |
| S07 | Some donors don't respond | 60% of donors respond fully (S); 20% stay low (N) and 20% are already high (R) | 20% of donors: 100% 0→0; 20% of donors: 100% 1→1; 60% of donors: 100% 0→1 | 60% | 20 | 50,000 | 345 | 99.31% | 0.860% |
| S08 | Some donors don't respond | 30% of donors respond fully; 70% stay low (N) | 70% of donors: 100% 0→0; 30% of donors: 100% 0→1 | 30% | 20 | 50,000 | 299 | 99.40% | 0.757% |
| S09 | Some donors don't respond | 30% of donors respond fully; 70% are already high before treatment (R) | 70% of donors: 100% 1→1; 30% of donors: 100% 0→1 | 30% | 20 | 50,000 | 285 | 99.43% | 0.726% |
| S10 | Some donors don't respond | 30% of donors respond fully; 35% stay low and 35% are already high | 35% of donors: 100% 0→0; 35% of donors: 100% 1→1; 30% of donors: 100% 0→1 | 30% | 20 | 50,000 | 327 | 99.35% | 0.820% |
| S11 | Some donors don't respond | as S07, with donor baselines shifted by 0 or 4 score units | 20% of donors: 100% 0→0; 20% of donors: 100% 1→1; 60% of donors: 100% 0→1 | 60% | 20 | 50,000 | 301 | 99.40% | 0.761% |
| S14 | Ties, uneven or empty samples | 85% of cells score 0 in both conditions; 10% rise, 5% fall | all donors: 85% 0→0, 10% 0→1, 5% 1→0 | 10% | 20 | 50,000 | 0 | 100.00% | 0.023% |
| S15 | Ties, uneven or empty samples | within-donor mixture (60% rise, 20% stay low, 20% stay high); each condition has 1 or 100 cells | all donors: 60% 0→1, 20% 0→0, 20% 1→1 | 60% | 1 or 100 | 50,000 | 0 | 100.00% | 0.023% |
| S16 | Ties, uneven or empty samples | within-donor mixture (30% rise, 35% low, 35% high); each condition empty with probability 10% | all donors: 30% 0→1, 35% 0→0, 35% 1→1 | 30% | 0 or 20 | 50,000 | 0 | 100.00% | 0.023% |
| S12 | — (assumption violated) | assumption violated: a donor's two conditions measured with correlated noise | all donors: 60% 0→1, 20% 0→0, 20% 1→1 | 60% | 20 | 50,000 | 0 | 100.00% | 0.023% |
| S13 | — (assumption violated) | assumption violated: clonal cells (each latent cell repeated 10 times) | all donors: 30% 0→1, 35% 0→0, 35% 1→1 | 30% | 20 | 50,000 | 0 | 100.00% | 0.023% |
| S17 | — (assumption violated) | assumption violated: selective capture (control keeps only low, treated only high cells) | all donors: 50% 0→0, 50% 1→1 | 0% | 20 | 50,000 | 50,000 | 0.00% | 100.000% |

### Supplementary Note 1

Derivations for the donor rule

This note derives the two limits of Fig. 1B (limit 1, set by the number of donors; limit 2, set by the effect size), BoundCell's guarantee and the fewest donors it can need (Figs. 1C, 2D and 4; Supplementary Table 2), why differences in donors' baselines do not affect a paired analysis, and the lower and upper bounds for claims about the donors measured (Figs. 4C and 5B; Supplementary Figs. 4 and 5). Throughout, the error level $\alpha$ is one-sided (0.05 in the paper), and percentages that are upper limits are rounded up and lower limits rounded down. Unless stated otherwise, a cell responds if its score strictly increases ($\delta = 0$); Lemma 3 and Section 6 treat a rise larger than an amount $\delta$. Each section opens with a plain-language summary; the mathematics follows.

#### 1 Setting

**Cells.** A cell has a score $Y(0)$ under control and $Y(1)$ under treatment. Each cell is measured once, under one condition, so which control cell would have become which treated cell (the *pairing*) is never observed (Fig. 1A). For donor $D$, the measured cells are drawn from the control distribution $F_D(t) = \mathrm{P}\{Y(0) \le t\}$ and the treated distribution $G_D(t) = \mathrm{P}\{Y(1) \le t\}$.

**Responding cells.** The share of donor $D$'s cells that respond is $\theta_D = \mathrm{P}_D\{Y(1) > Y(0)\}$. It depends on the pairing, which the data do not reveal.

**The claim about the population.** Donors come from a population, weighted equally: $\theta = \mathrm{E}[\theta_D]$, the expected share of responding cells of a donor drawn from it. The claim “at least $q$ of cells respond” is supported when a lower bound $L$ computed from the data satisfies $L \ge q$. The bound is *valid* at level $\alpha$ if $\mathrm{P}\{L > \theta\} \le \alpha$ for every population allowed.

**Assumptions** (as in the main text). Donors are independent draws from a stable population, recruited in an order that does not depend on their data; within each condition, cells are captured without bias; condition labels are correct. No assumption is made about how donors differ or about the pairing: a population may contain donors whose cells do not respond, and any pairing is allowed. Analyses that add assumptions—for example that every donor responds, or that donor effects are normally distributed—are not bound by the limits below, but their conclusions then rest on assumptions that a few donors cannot check.

**Design.** In a *paired* design each donor's cells are split into a control and a treated portion.

**Perfect data.** Within every donor, the treated distribution lies entirely above the control distribution, and each donor's distributions $F_D$ and $G_D$ are known exactly (unlimited cells). Then every cell of every measured donor responds, whatever the pairing. With a finite number of cells, we say instead that a donor's *measured cells are perfectly separated* when every measured treated cell scores above every measured control cell.

#### 2 Limit 2: what one donor's cells can show

**In brief.** Because the pairing is unknown, a donor's cells can only show the share of cells that must have risen under the least favourable pairing. This share is the largest gap, over all score lines, between the share of treated cells above the line and the share of control cells above it. With unlimited donors and cells, no analysis can guarantee more.

**Lemma 1** (guaranteed share)**.** *For any pairing,* $\theta_D \ge \Delta_D := \max\{0,\ \sup_t\,[F_D(t) - G_D(t)]\}$.

*Proof.* For any score line $t$, a cell with $Y(0) \le t < Y(1)$ responds. Hence $\theta_D \ge \mathrm{P}\{Y(0) \le t, Y(1) > t\} = \mathrm{P}\{Y(0) \le t\} - \mathrm{P}\{Y(0) \le t, Y(1) \le t\} \ge F_D(t) - G_D(t)$. □

Since $F_D(t) - G_D(t) = [1 - G_D(t)] - [1 - F_D(t)]$, the gap at line $t$ is the share of treated cells above $t$ minus the share of control cells above $t$; this is the comparison drawn in Fig. 1A.

**Lemma 2** (the guaranteed share cannot be improved)**.** *For any distributions $F_D$ and $G_D$, ties included, some pairing has exactly* $\theta_D = \Delta_D$.

*Proof.* Write $F = F_D$, $G = G_D$, $\Delta = \Delta_D$, and let $F^{-1}(v) = \inf\{y : F(y) \ge v\}$ (similarly $G^{-1}$). Then $G^{-1}(v) \le y$ if and only if $v \le G(y)$, and $F(F^{-1}(v)) \ge v$. Let $U$ be uniform on $(0, 1)$ and pair $Y(0) = F^{-1}(U)$ with $Y(1) =$

$G^{-1}\big((U - \Delta) \bmod 1\big)$. Since $(U - \Delta) \bmod 1$ is again uniform, $Y(0)$ and $Y(1)$ have distributions $F$ and $G$. If $U > \Delta$, then $G(Y(0)) \geq F(Y(0)) - \Delta \geq U - \Delta$, so $Y(1) = G^{-1}(U - \Delta) \leq Y(0)$: the cell does not respond. If $0 < U < \Delta$, write $y = Y(0)$. Every line $t < y$ has $F(t) < U$, so $F(t) - G(t) < U < \Delta$ there; the supremum $\Delta$ is therefore approached by lines $t \geq y$, where $F(t) - G(t) \leq 1 - G(y)$. Hence $G(y) \leq 1 - \Delta < 1 - \Delta + U$, so $Y(1) = G^{-1}(1 - \Delta + U) > y$: the cell responds. The event $U = \Delta$ has probability 0, so $\theta_D = \mathrm{P}\{U < \Delta\} = \Delta$. □

Lemmas 1 and 2 are Makarov's bound[1–4], used for treatment-effect distributions by Fan and Park[5]. BoundCell's plug-in bound for one donor is Lemma 1 applied to the donor's measured cells, with ties treated as non-response; by Lemma 2 it cannot be improved without assumptions about the pairing.

**Lemma 3** (a rise larger than $\delta$)**.** *For a fixed $\delta \geq 0$, let $\theta_D(\delta) = \mathrm{P}_D\{Y(1) - Y(0) > \delta\}$. For any pairing, $\theta_D(\delta) \geq \Delta_D(\delta) := \max\big\{0,\ \sup_t\,[F_D(t) - G_D(t + \delta)]\big\}$, and some pairing attains equality.*

*Proof.* $Y(1) - Y(0) > \delta$ if and only if $Y(1) > Y(0) + \delta$, and the shifted control score $Y(0) + \delta$ has distribution function $F_D(t - \delta)$. Lemmas 1 and 2, applied to $Y(0) + \delta$ and $Y(1)$, give the bound $\sup_s[F_D(s - \delta) - G_D(s)]$, which equals $\sup_t[F_D(t) - G_D(t + \delta)]$ with $s = t + \delta$, and a pairing that attains it. □

BoundCell therefore handles $\delta > 0$ by adding $\delta$ to every control score. The shifted scores satisfy the same assumptions, so, for $\delta$ fixed before the analysis, Lemma 4, Theorem 2 and Section 6 hold with $\theta_D(\delta)$ and $\Delta_D(\delta)$ in place of $\theta_D$ and $\Delta_D$. A decrease is analysed by reversing the sign of the score.

**Limit 2.** Every cell is measured under one condition only, so the data from any number of donors and cells have the same distribution whichever pairing holds within donors. Replacing each donor's pairing by the one of Lemma 2 changes nothing observable and gives a population whose share of responding cells is

$$\theta_{\mathrm{ID}} := \mathrm{E}[\Delta_D],$$

which is at most the true share $\theta$ (Lemma 1). Hence, for $q > \theta_{\mathrm{ID}}$, any valid analysis supports “at least $q$” with probability at most $\alpha$, whatever the numbers of donors and cells: $\mathrm{P}\{L \geq q\}$ is the same in both populations and is at most $\alpha$ in the re-paired one.

**Normal shift (Fig. 1B).** Suppose a donor's control scores are normal with mean $\mu$ and SD $\sigma$, and treatment shifts the whole distribution up by $d$ SDs. With $z = (t - \mu)/\sigma$, the gap is $\Phi(z) - \Phi(z - d)$, where $\Phi$ is the standard normal distribution function. It is largest where the two normal densities are equal, $z = d/2$, the line halfway between the two means, so

$$\Delta = \Phi(d/2) - \Phi(-d/2) = 2\Phi(d/2) - 1.$$

A shift of 0.5, 1, 2, 3 and 4 SD can show at most 19.8%, 38.3%, 68.3%, 86.7% and 95.5% of cells responding. Conversely, guaranteeing a share $r$ requires the treated distribution to be shifted by at least $d = 2\Phi^{-1}\big((1 + r)/2\big)$ SD: 0.507 SD for 20% and $2\Phi^{-1}(0.75) = 1.349$ SD for 50% (shown as 1.35 SD in Fig. 1B, where every cell is shifted by the same amount). Only the shapes of $F_D$ and $G_D$ matter, not where the donor starts (Section 5). Supplementary Fig. 1 uses the same relation in reverse to express each donor's shown share as an equivalent shift, its response strength.

### 3 Limit 1: what $N$ donors can show (paired designs)

**In brief.** A population may include donors whose cells do not respond. Even if such donors are common, a study of $N$ donors can, by chance, include none of them, and its data then look exactly as if every donor had responded. A valid analysis must allow for this. The strongest claim that $N$ donors can support for certain is therefore $\alpha^{1/N}$, however many cells are measured and however the donors are analysed.

**Theorem 1** (donor limit, paired)**.** *In a paired design with $N$ donors, let $L$ be any valid lower bound and let the population have $\theta > 0$. For every $0 < q \leq \theta$,*

$$\mathrm{P}\{L \geq q\} \leq \alpha\,(\theta/q)^N.$$

*The same holds with $\theta_{\mathrm{ID}}$ in place of $\theta$. With perfect data ($\theta = \theta_{\mathrm{ID}} = 1$), the claim “at least $q$” can be supported with certainty only if $q^N \leq \alpha$, that is $q \leq \alpha^{1/N}$, or $N \geq \ln \alpha / \ln q$.*

*Proof.* Take $\varepsilon \in (0, 1)$ with $(1 - \varepsilon)\theta < q$. In the contaminated population $Q_\varepsilon$, each donor is drawn from the original population $Q$ with probability $1 - \varepsilon$ and is otherwise a donor whose cells do not change. Then $\theta(Q_\varepsilon) = (1 - \varepsilon)\theta < q$, so validity under $Q_\varepsilon$ gives $\mathrm{P}_{Q_\varepsilon}\{L \geq q\} \leq \mathrm{P}_{Q_\varepsilon}\{L > \theta(Q_\varepsilon)\} \leq \alpha$. With probability $(1 - \varepsilon)^N$ none of the $N$ donors is a non-responder, and the data then have exactly their distribution under $Q$. Hence $(1 - \varepsilon)^N\,\mathrm{P}_Q\{L \geq q\} \leq \mathrm{P}_{Q_\varepsilon}\{L \geq q\} \leq \alpha$. Letting $\varepsilon$ decrease to $1 - q/\theta$ gives the bound. For $\theta_{\mathrm{ID}}$, apply the same argument to the re-paired population of Section 2, which produces the same data. □

This is the classical argument for the impossibility of certain nonparametric procedures[6]. The limit $\alpha^{1/N}$ is the one-sided Clopper–Pearson lower bound after $N$ successes in $N$ trials[7] (the success-run formula).

*Remark.*

1. *More cells do not help*: the argument never uses the number of cells.
2. *Checking after every donor, or a pilot followed by more donors, does not help either.* For any rule that decides when to stop, and any bound $L$ that is valid at the stop (as BoundCell's is, Section 4),

   $$\mathrm{P}\{L \geq q \text{ and the study stops with at most } N \text{ donors}\} \leq \alpha(\theta/q)^N.$$

   Couple the two populations donor by donor: draw each donor from $Q$ and independently mark it, with probability $\varepsilon$, to be replaced by a non-responder. If none of the first $N$ donors is marked, which has probability $(1-\varepsilon)^N$ and is independent of the data under $Q$, the data, the decision to stop and $L$ are the same in both populations up to the stop.
3. *The limit is attained with perfect data.* With every donor's distributions known (unlimited cells), the rule “report $\alpha^{1/N}$ if every donor's treated distribution lies entirely above its control distribution, otherwise 0” is valid: such a donor has $\theta_D = 1$, so a donor is separated with probability at most $\theta$, and if $\alpha^{1/N} > \theta$ the rule overstates with probability at most $\theta^N < \alpha$. It supports $\alpha^{1/N}$ whenever the data are perfect, but reports 0 as soon as one donor is not separated, so it is of no practical use. With finitely many cells the rule is not valid, because a donor whose cells do not respond can, by chance, have perfectly separated measured cells.
4. *Claims about the donors measured* (Fig. 4C) say nothing about donors outside the study and are not limited by Theorem 1 (Section 6).

| Donors $N$ | 3 | 4 | 6 | 8 | 10 | 20 | 45 |
| --- | --- | --- | --- | --- | --- | --- | --- |
| Limit 1, $\alpha^{1/N}$ ($\alpha = 0.05$) | 37% | 48% | 61% | 69% | 75% | 87% | 94% |

The fewest donors for each claim are listed in Supplementary Table 2 and in Table 1 below; for example, 2 donors for $\geq$20%, 5 for $\geq$50% and 29 for $\geq$90%.

**The two limits together.** When the data are not perfect, Theorem 1 with $\theta_{\mathrm{ID}}$ shows that a claim can be supported with certainty only if $q \leq \alpha^{1/N}\theta_{\mathrm{ID}}$. If every donor's cells shift by $d$ SD, this is $\alpha^{1/N}(2\Phi(d/2) - 1)$: for a shift of 1 SD and 20 donors, at most 33%, below both limit 1 (87%) and limit 2 (38.3%). Fig. 1B shows each limit separately; whichever is lower is always a cap, and together they are tighter. With unlimited cells, it is attained for populations in which every donor has the same $\Delta_D = s$, by the rule of Remark 3 with “every donor's $\Delta_D$ is at least $s$” in place of separation and $s\,\alpha^{1/N}$ in place of $\alpha^{1/N}$.

### 4 BoundCell's claims about the population

**In brief.** For each new donor, BoundCell measures the gap between the donor's control and treated cells at a score line (a quantile of the donor's control cells) chosen from the earlier donors before this donor is analysed. On average this gap never exceeds the share of the donor's cells that truly respond. BoundCell turns the gaps into evidence by betting: if the claim is false, the evidence is not expected to grow, so the chance that it ever reaches $1/\alpha$ is at most $\alpha$, at whichever donor the experiment stops. Because one donor can at most roughly double the evidence, BoundCell needs at least 6 donors for any claim and at least 8 for $\geq$20%, whatever the data.

#### 4.1 The contrast of one donor

BoundCell compares the two conditions at score lines placed at the control quantile levels $j/32$, $j = 1, \ldots, 31$. For a donor with $m$ control and $n$ treated cells, let

$$k_j = \min\{m,\ \max(1, \lceil j(m+1)/32 \rceil)\}, \qquad t_j = \text{the } k_j\text{-th smallest control score},$$

$$Z_j = \frac{k_j}{m+1} - \frac{n_j}{n} \in [-1, 1],$$

where $n_j$ of the $n$ treated cells score at most $t_j$. (A donor with no control or no treated cells contributes $Z_j = 0$.)

**Lemma 4** (the contrast is conservative)**.** *Whatever the score distributions, including ties,* $\mathrm{E}[Z_j] \leq \Delta_D \leq \theta_D$ *for every level* $j$.

*Proof.* Given $t_j$, the treated cells are independent of it, so the expected share of treated cells at or below $t_j$ is $G_D(t_j)$. The $k$-th smallest of $m$ control scores can be written $t_j = F_D^{-1}(U_{(k)})$, where $U_{(k)}$ is the $k$-th smallest of $m$ uniform variables, with mean $k/(m+1)$; since $F_D(F_D^{-1}(u)) \geq u$, $\mathrm{E}[F_D(t_j)] \geq k/(m+1)$, with equality when $F_D$ is continuous. Hence $\mathrm{E}[Z_j] \leq \mathrm{E}[F_D(t_j) - G_D(t_j)] \leq \Delta_D$, and $\Delta_D \leq \theta_D$ by Lemma 1. □

#### 4.2 Evidence, and why the guarantee holds whenever the experiment stops

Donors are analysed in recruitment order; the first donor only initialises. Before donor $i \geq 2$ is opened, BoundCell fixes the level $J_i$ with the largest sum of the earlier donors' contrasts, and a stake $c_i = 0.99$ if that sum is positive and $c_i = 0$ otherwise. The evidence against “$\theta \leq u$” after $N$ donors is

$$K_N(u) = \prod_{i=2}^{N} \left\{ 1 - c_i + c_i \, \frac{1 + Z_{i,J_i}}{1 + u} \right\},$$

which decreases in $u$. The lower bound $L_N$ is the largest $u \in [0, 1]$ with $K_N(u) \geq 1/\alpha$, or 0 if there is none.

**Theorem 2** (anytime guarantee)**.** *If donors are independent draws from the population,* $\mathrm{P}\{L_N > \theta \textit{ for some } N \geq 1\} \leq \alpha$. *The guarantee therefore holds at whichever donor the experiment stops, however the decision to stop is made (Fig. 1C).*

*Proof.* Set $u = \theta$. Given the earlier donors, $J_i$ and $c_i$ are fixed and donor $i$ is a new, independent draw, so by Lemma 4, $\mathrm{E}[Z_{i,J_i} \mid \text{earlier donors}] \leq \mathrm{E}[\Delta_D] = \theta_{\mathrm{ID}} \leq \theta$. Each factor is therefore non-negative ($Z \geq -1$) with conditional mean at most $1 - c_i + c_i(1 + \theta)/(1 + \theta) = 1$, so $K_N(\theta)$ is a non-negative supermartingale starting at 1. Ville's inequality[8] gives $\mathrm{P}\{\sup_N K_N(\theta) \geq 1/\alpha\} \leq \alpha$. Finally, $L_N > \theta$ implies $K_N(\theta) \geq K_N(L_N) \geq 1/\alpha$, because $K_N$ decreases in $u$. $\square$

This is a betting confidence sequence for a bounded mean[9,10], applied to donors' contrasts. The same proof with $u = \theta_{\mathrm{ID}}$ gives $\mathrm{P}\{L_N > \theta_{\mathrm{ID}} \text{ for some } N\} \leq \alpha$: BoundCell's bound is in fact a lower bound for the share that the data can show, which never exceeds the true share. The guarantee is for the recruitment order actually used; the minimum over several orders is also valid, but a median over orders is a summary, not a guarantee. The guarantee was validated in 14 scenarios with 50,000 simulated experiments each (Fig. 5A).

#### 4.3 The fewest donors BoundCell can need

Since $Z \leq 1$ and $c_i \leq 0.99$, one donor multiplies the evidence by at most $1 - 0.99 + 0.99 \times 2/(1 + u) \leq 1.99$. As $1.99^4 = 15.7 < 20$, BoundCell supports no positive claim with 5 or fewer donors (4 donors adding evidence), whatever the data and the number of cells.

When a donor's measured cells are perfectly separated, no treated cell lies at or below a control score line, so $Z_j = k_j/(m + 1)$, largest at the top level:

$$X(m) = \frac{k_{31}}{m + 1}, \qquad \text{for example } X(100) = 98/101, \quad X(200) = 65/67.$$

For any data, $Z_j \leq X(m)$. If every donor's measured cells are perfectly separated, the top level (or a level with the same contrast) and the stake 0.99 are chosen from the second donor on, so with $m$ control cells per donor

$$K_N(u) = f_m(u)^{N-1}, \qquad f_m(u) = 0.01 + 0.99 \, \frac{1 + X(m)}{1 + u}.$$

This gives two closed forms:

- **Earliest stop** for a claim $q < X(m)$ (otherwise $f_m(q) \leq 1$ and the claim is out of reach):

  $$N^*(q) = 1 + \lceil \ln(1/\alpha)/\ln f_m(q) \rceil.$$

  For example, with 200 control cells and $q = 20\%$, $f = 1.635$ and $\ln 20/\ln f = 6.09$, so 7 donors must add evidence and $N^* = 8$; for $q = 50\%$, $f = 1.310$, $\ln 20/\ln f = 11.08$ and $N^* = 13$.
- **Strongest claim with $N$ donors** (perfect-data ceiling):

  $$u_N = \max\{0, \; 0.99\,(1 + X(m))/(\alpha^{-1/(N-1)} - 0.01) - 1\}.$$

  With 100 cells per donor and condition, 6, 7, 8, 10, 13 and 20 donors can support at most 7.8%, 19.2%, 28.0%, 40.9%, 53.2% and 68.1%.

With different cell numbers, each donor contributes its own factor $f_{m_i}$ and the first donor's cells do not count, provided the first donor has at least 31 control cells or all donors have the same number (with fewer cells several top levels tie, and BoundCell takes the lowest of the tied levels). This reproduces the perfect-data values of Fig. 4B (8 donors × 120 cells: 28.3%; 12 × 80: 50.1%; 24 × 40: 73.3%; 40 × 24: 81.4%) and the limit for Kang's 8 donors in Fig. 4C (28.2%, the largest value over all recruitment orders).

**Dependence on the number of cells.** Because the levels are in steps of $1/32$ and $k_j$ is rounded up, $X(m)$ does not increase steadily with $m$: from 31 cells on it varies between $31/32$ and $62/63$, the largest value, reached at $m = 62$ (with fewer cells it is smaller). The earliest stop therefore varies slightly with the number of cells (Table 1). With 62 control cells per donor, for example, BoundCell reaches 50.7% at 12 donors. Using $Z \leq X(m) \leq 62/63$ for any data, one donor multiplies the evidence by at most 1.647 at $q = 20\%$ and 1.320 at $q = 50\%$; since $\ln 20/\ln 1.647 = 6.005$ and $\ln 20/\ln 1.320 = 10.80$, BoundCell needs at least 8 donors for $\geq 20\%$ and 12 for $\geq 50\%$, whatever the data and the number of cells.

Table 1: Fewest donors for the claim “at least $q$ of cells respond” ($\alpha = 0.05$). Any analysis: perfect data, Section 3. BoundCell: earliest stop when every donor’s measured cells are perfectly separated, with the stated number of control cells per donor.

| | Any analysis | BoundCell, earliest stop | | |
|---|---|---|---|---|
| Claim $q$ | paired | 200 cells | 100–5,000 cells | any number of cells |
| 10% | 2 | 7 | 7 | 7 |
| 20% | 2 | 8 | 8 | 8 |
| 30% | 3 | 9 | 9 | 9 |
| 40% | 4 | 10 | 10 | 10 |
| 50% | 5 | 13 | 12–13 | 12 |
| 60% | 6 | 16 | 16 | 16 |
| 70% | 9 | 22 | 22 | 21 |
| 80% | 14 | 35 | 34–35 | 33 |
| 90% | 29 | 85 | 78–87 | 71 |

**Why BoundCell needs more donors than limit 1.** The rule that attains limit 1 (Section 3, Remark 3) stakes everything on perfect data and reports nothing if a single donor is imperfect. BoundCell stakes 99% on a bounded contrast: a perfectly separated donor raises the evidence at most 1.65-fold at $q = 20\%$, but a partial response still adds evidence, and a donor whose contrast is 0 lowers it only to 0.835 times (a donor whose cells fall can lower it to 0.01 times). This is the price of a guarantee that holds when responses are partial, donors differ, and the experiment stops at any donor.

### 5 Paired analyses are unaffected by donors’ baselines

**In brief.** In a paired analysis each donor is compared only with itself. Where a donor starts, and the units of its scores, therefore do not matter.

**Proposition 1.** *Let $h_D$ be any strictly increasing function, possibly different for each donor, for example adding a donor-specific baseline or multiplying by a donor-specific positive factor. Replacing every score of donor $D$, in both conditions, by its image under $h_D$ changes neither $\theta_D$ nor $\Delta_D$, nor anything BoundCell computes: the contrasts $Z_j$, the chosen levels and stakes, the evidence $K_N$, the bound $L_N$, and the per-donor bounds of Section 6.*

*Proof.* $h_D(Y(1)) > h_D(Y(0))$ if and only if $Y(1) > Y(0)$, so $\theta_D$ is unchanged, and $\Delta_D$ is unchanged because the shares of cells at or below corresponding lines are the same. In the contrast, $k_j$ depends only on $m$; the order of the control scores is preserved, so the line $t_j$ moves to $h_D(t_j)$; and a treated score is at most $t_j$ if and only if its image is at most $h_D(t_j)$. Every $Z_j$ is therefore unchanged, and everything else is computed from the $Z_j$. The same holds for the empirical distributions used in Section 6. $\square$

Differences between donors in where they start therefore cost nothing (Fig. 3 pools both baseline settings). Differences in how much donors respond, relative to their cell-to-cell variation, do change $\Delta_D$ and do cost donors (Fig. 3). With $\delta > 0$, Proposition 1 holds for donor-specific shifts $h_D(y) = y + b_D$ but not for rescalings, which change $\delta$ relative to the scores.

### 6 Claims about the donors measured

**In brief.** For the donors actually in the study, the sampling of donors plays no role, so limit 1 does not apply; the only uncertainty is which cells happened to be captured. BoundCell widens each donor’s control and treated distributions by a band that holds for all donors at once with probability $1 - \alpha$, and takes the least favourable pairing within the bands.

For donors $D = 1, \ldots, n$ in the study, with empirical distributions $\hat{F}_D$ and $\hat{G}_D$, the error level is split into $\alpha/(2n)$ per donor and condition (Fig. 5B spreads $\alpha = 0.04$ over 120 bands: 20 donors × 2 conditions × 3 scores). For a sample of $c$ cells and level $a$, the band

$$\varepsilon = \sqrt{\ln(2/a)/(2c)}$$

satisfies $\mathrm{P}\{\sup_t |\hat{F}(t) - F(t)| > \varepsilon\} \le a$ (the Dvoretzky–Kiefer–Wolfowitz inequality with Massart's constant[11,12]). With the bands $\varepsilon_{D0}$ and $\varepsilon_{D1}$ of donor $D$'s control and treated cells, BoundCell reports

$$\ell_D = \max\left\{0,\ \sup_t\left[(\hat{F}_D(t) - \varepsilon_{D0}) - (\hat{G}_D(t) + \varepsilon_{D1})\right]\right\} \quad \text{and} \quad \frac{1}{n}\sum_{D=1}^{n} \ell_D.$$

**Theorem 3** (claims about the donors measured)**.** $\mathrm{P}\left\{\frac{1}{n}\sum_D \theta_D \ge \frac{1}{n}\sum_D \ell_D\right\} \ge 1 - \alpha$, *where $\theta_D$ is the share of all of donor $D$'s cells, not only the captured ones, that respond.*

*Proof.* By the union bound, all $2n$ bands hold at once with probability at least $1 - \alpha$. On that event $F_D(t) \ge \hat{F}_D(t) - \varepsilon_{D0}$ and $G_D(t) \le \hat{G}_D(t) + \varepsilon_{D1}$ for all $t$, so by Lemma 1, $\theta_D \ge F_D(t) - G_D(t) \ge (\hat{F}_D(t) - \varepsilon_{D0}) - (\hat{G}_D(t) + \varepsilon_{D1})$ for every line $t$. Hence $\theta_D \ge \ell_D$ for every donor, and the average follows. □

**Proposition 2** (every $\delta$ at once)**.** *For $\delta \ge 0$ let*

$$\ell_D(\delta) = \max\left\{0,\ \sup_t\left[(\hat{F}_D(t) - \varepsilon_{D0}) - (\hat{G}_D(t + \delta) + \varepsilon_{D1})\right]\right\}.$$

*With probability at least $1 - \alpha$, $\theta_D(\delta) \ge \ell_D(\delta)$ for every donor $D$ and every $\delta \ge 0$ at once. The thresholds may therefore differ between donors and may be chosen after the data are seen: for any $\delta_1, \ldots, \delta_n \ge 0$, $\frac{1}{n}\sum_D \theta_D(\delta_D) \ge \frac{1}{n}\sum_D \ell_D(\delta_D)$ on the same event.*

*Proof.* The event of Theorem 3 does not involve $\delta$. On it, $F_D(t) \ge \hat{F}_D(t) - \varepsilon_{D0}$ and $G_D(t + \delta) \le \hat{G}_D(t + \delta) + \varepsilon_{D1}$ for every $t$ and $\delta$, so by Lemma 3, $\theta_D(\delta) \ge F_D(t) - G_D(t + \delta) \ge (\hat{F}_D(t) - \varepsilon_{D0}) - (\hat{G}_D(t + \delta) + \varepsilon_{D1})$ for every $t$, $\delta$ and $D$. □

The curve of $\frac{1}{n}\sum_D \ell_D(\delta)$ against $\delta$ is therefore a simultaneous lower bound, and a threshold can be chosen after inspecting it. Supplementary Fig. 4 expresses $\delta_D$ in multiples of the sample SD of donor $D$'s control scores. This applies only to claims about the donors measured. For a claim about the population, the score and $\delta$ must be fixed before the analysis, because the evidence of Section 4 is built for one fixed $\delta$.

**Proposition 3** (upper bound, ties included)**.** *Let $\hat{F}_D(t^-)$ be the share of donor $D$'s measured control cells that score below $t$, and*

$$U_D(\delta) = 1 - \max\left\{0,\ \sup_t\left[\max\{0, \hat{G}_D(t + \delta) - \varepsilon_{D1}\} - \min\{1, \hat{F}_D(t^-) + \varepsilon_{D0}\}\right]\right\}.$$

*On the event of Theorem 3, $\theta_D(\delta) \le U_D(\delta)$ for every donor and every $\delta \ge 0$. Hence, with probability at least $1 - \alpha$, $\frac{1}{n}\sum_D \ell_D(\delta) \le \frac{1}{n}\sum_D \theta_D(\delta) \le \frac{1}{n}\sum_D U_D(\delta)$.*

*Proof.* A cell with $Y(1) \le t + \delta$ and $Y(0) \ge t$ has $Y(1) - Y(0) \le \delta$ and does not respond; at $\delta = 0$ this includes a cell whose score is unchanged. Hence $1 - \theta_D(\delta) \ge \mathrm{P}\{Y(1) \le t + \delta,\ Y(0) \ge t\} \ge \mathrm{P}\{Y(1) \le t + \delta\} - \mathrm{P}\{Y(0) < t\} = G_D(t + \delta) - F_D(t^-)$. The left limit $F_D(t^-) = \mathrm{P}\{Y(0) < t\}$ appears because a control cell scoring exactly $t$ is among the cells that cannot respond. A band that holds at every line also holds for the left limits, $|\hat{F}_D(t^-) - F_D(t^-)| \le \varepsilon_{D0}$. On the event of Theorem 3, therefore, $G_D(t + \delta) \ge \max\{0, \hat{G}_D(t + \delta) - \varepsilon_{D1}\}$ and $F_D(t^-) \le \min\{1, \hat{F}_D(t^-) + \varepsilon_{D0}\}$; the truncation keeps both inequalities because distribution functions lie in $[0, 1]$. So $1 - \theta_D(\delta)$ is at least the bracket for every $t$, and at least 0. □

For known distributions, $1 - \max\{0, \sup_t [G_D(t + \delta) - F_D(t^-)]\}$ is the largest share of responding cells over all pairings, as $\Delta_D(\delta)$ is the smallest (checked by linear programming; Section 7). Fig. 5B uses $\delta = 0$ and the same 120 bands for the lower and the upper bound.

For Kang's 8 donors, the band for a donor with 119 control cells at $\alpha/16$ is 0.165, and the claim about these 8 donors is at least 63% (Fig. 4C). This construction says nothing about other donors; for future donors, Section 4 applies (Kang after 8 donors: at least 25% whichever of the 40,320 recruitment orders is used, as shown in Fig. 4C, with median 26%; at most 28.2% even with perfect data). The construction was validated with known answers in Supplementary Fig. 5a.

### 7 Numerical verification

Every number in this note was recomputed by the accompanying code, and each result was checked numerically:

- Lemmas 1 and 2: for 300 random pairs of discrete distributions with ties, the smallest share of responding cells over all pairings (linear programming) equals $\max\{0, \max_t [F(t) - G(t)]\}$ (largest difference $3 \times 10^{-16}$); the pairing of Lemma 2 gives $2\Phi(d/2) - 1$ for normal shifts of 0.5, 1 and 3 SD.
- Lemma 3 and the remark after Proposition 3: for 300 random pairs of discrete distributions with ties and $\delta = 0$, 0.5, 1 and 2, the smallest and largest shares of responding cells over all pairings (linear programming) equal $\max\{0, \sup_t [F(t) - G(t + \delta)]\}$ and $1 - \max\{0, \sup_t [G(t + \delta) - F(t^-)]\}$ (largest difference $6 \times 10^{-16}$).
- Lemma 4: for normal shifts of 0, 0.5, 1 and 3 SD, 10, 50 and 200 control cells and five levels, the expectation of the contrast, computed by numerical integration, never exceeds $\Delta_D$.
- Section 4: the closed forms agree with the frozen BoundCell code on perfectly separated donors (100 cells, 1 to 20 donors; 62 cells, 50% at 12 donors) and reproduce Supplementary Table 2 and the perfect-data values of Figs. 4B and 4C.
- Proposition 1: after donor-specific shifts, rescalings and exponential transformations of 16 simulated donors, BoundCell’s whole sequence of bounds and the per-donor bounds of Section 6 are unchanged.
- Theorem 1: the limit reproduces Supplementary Table 2. In an earlier verification, the contamination arguments were checked by exact enumeration of small populations and the attaining rule of Section 3, Remark 3, by exact calculation.

### Supplementary Note 2

Extended figure descriptions and analysis settings

This note gives the details that the main figure legends leave out: data, settings, counts and further results for each main figure. The procedures are described in Methods and derived in Supplementary Note 1. Throughout, a cell responds if its score strictly increases ($\delta = 0$), the error level is one-sided $\alpha = 0.05$, lower bounds are rounded down, upper limits are rounded up, and observed rates are rounded to the nearest value.

#### 1 Figure 1

**A.** Cell colour and horizontal position encode the response score on a 14-step scale. The example uses 10 control cells with scores 1–10 and 10 treated cells with scores 5–14. If every cell rose by the same amount, all 10 cells increased (100%). If only the four lowest control cells rose (scores 1–4 to 11–14) and the others kept their scores, 4 of 10 cells increased (40%). Every pairing that fits the two sets of scores has at least 40% increasing cells. The bottom row shows, for every score line, the fraction of control cells and of treated cells below it; the largest gap between the two curves (40%; the dashed line marks one line where it is reached) equals this minimum (Supplementary Note 1, Lemmas 1 and 2). With a finite number of cells, BoundCell reports a version of this minimum that carries an error guarantee.

**B.** *Limit 1, donors (even with perfect data).* Every cell is measured perfectly, cells per donor are unlimited and the response is as clear as possible. The population could contain full responders and non-responders, with responders slightly below a share $q$. All $N$ sampled donors would then look like full responders with probability up to $q^N$, and ruling this out at level $\alpha$ requires $q^N \leq \alpha$. The strongest claim any valid analysis can support for certain is therefore $q = \alpha^{1/N}$, the one-sided exact (Clopper–Pearson) bound when every donor responds, applied to donors as the independent units. A claim of $\geq$50% needs 5 donors and $\geq$90% needs 29; 20 donors can support at most 87%. More cells do not move this curve. *Limit 2, effect size (even with unlimited donors).* If every cell’s score shifts by $d$ control standard deviations (normally distributed scores), the most the data can ever guarantee is $2\Phi(d/2) - 1$: at most 19.8% for a shift of 0.5 SD, 38.3% for 1 SD and 86.7% for 3 SD. Guaranteeing 50% requires every cell to rise by at least 1.35 SD. *Reading.* Both limits hold for any analysis and are necessary conditions, not predictions of how many donors a study will need. They apply to paired designs.

**C.** The four steps are: (1) fix the score, the response threshold and the claim in advance, and check with panel B that the claim is within reach of the donor budget; (2) start with the smallest number of donors at which BoundCell could support the claim, which depends only on the claim and the error level (Supplementary Table 2); (3) check after every further donor, or after every small batch if donors are processed in batches; (4) stop as soon as the guaranteed minimum reaches the claim, or report “not enough evidence” when the donor budget is used up. The guarantee holds at whichever check the experiment stops, because the inference remains valid when the number of donors depends on the data (Supplementary Note 1, Theorem 2). Checking more often therefore costs no error, only analysis runs. Reaching the minimum does not mean that the claim will be supported: when the treatment has no effect, the experiment runs to the budget and reports “not enough evidence”. Each donor’s control and treated portions must be processed in the same batch, so that batch differences cannot look like a response; differences between donors, including those from processing donors in different batches, are allowed.

**D.** The bars illustrate a claim about the donors measured ($\geq$60%) and a claim about the donor population ($\geq$20%); they are not results.

#### 2 Figure 2

**Studies and scores.** Each cell’s score is the equal-weight mean of $\log(1 + \text{counts per 10,000})$ over a gene set. Each score measures the treatment response that the original study analysed, in the same cell type and at the same time point, and its gene set comes from outside the replayed data.

- *Randolph*: CD4 T cells, influenza vs mock infection at 6 h, 90 donors. Score: MSigDB Hallmark interferon-$\alpha$ response (95 genes). The authors’ own interferon score combined the Hallmark interferon-$\alpha$ and interferon-$\gamma$ sets; the replay uses the interferon-$\alpha$ set only.
- *Aquino*: B cells (author-annotated B lineage, all subtypes pooled), influenza A virus vs unstimulated at 6 h, 222 donors. Score: the same Hallmark set. The authors’ ISG activity score used the union of the Hallmark interferon-$\alpha$ and interferon-$\gamma$ sets without the inflammatory-response genes (174 genes); the replay uses the interferon-$\alpha$ set only.

C1S is absent from the matrix, so the score averages the other 94 genes, without imputation. The median number of B cells per donor was about 134 (unstimulated) and 144 (influenza). Monocytes were not analysed: their median per donor fell from about 272 to 142 under influenza, which violates the assumption of unbiased capture.

- *Soskic*: presorted naive CD4 T cells, anti-CD3/anti-CD28 stimulated vs unstimulated at 16 h, 105 donors. Score: the genes up-regulated in naive CD4 T cells after 16 h of TCR/CD28 stimulation versus resting in an independent bulk RNA-seq study (Cano-Gamez et al. 2020, Supplementary Data 2, “TN stim 16h”), at that study’s threshold ($\log_2$ fold change $> 1$, FDR $< 0.05$; 3,143 entries). Of these, 3,007 genes mapped one-to-one to the Soskic matrix and were used with equal weights; the other 136 entries had unresolved identifiers or annotation conflicts and were excluded without imputation. The 3 donors of the source study may also belong to the 105-donor pool; this could not be verified. Results with the interferon-$\alpha$ score are in Supplementary Fig. 2.

**Rule and inference.** Donors are added along a recruitment order fixed in advance, with a check after every donor. The study stops at the first check where the guaranteed minimum for the donor population (donors weighted equally, donor as the independent unit) reaches 20%; if it never does, “not enough evidence” is reported at 45 donors. The guaranteed minimum cannot reach 20% before the 8th donor: the first donor only initialises the evidence, and each later donor can raise it at most about 1.65-fold, so at least seven are needed to reach the required 20-fold. The minimum need not rise with every added donor, because a donor with a weaker response lowers the evidence accumulated so far.

**A–C.** The three studies stopped at 8 donors with guaranteed minima of 23.4% (Randolph), 25.8% (Aquino) and 21.2% (Soskic). Continued to 45 donors, the minima were 79.5%, 80.1% and 71.0%.

**D.** Claims of $\geq$10%, $\geq$20%, $\geq$30% and $\geq$50% were first supported at 7, 8, 9 and 14 donors in Randolph; at 7, 8, 9 and 14 in Aquino; and at 7, 8, 10 and 16 in Soskic. $\geq$70% needed 28, 26 and 36 donors. $\geq$80% was reached at 44 donors in Aquino; with all 45 donors Randolph reached 79.5% and Soskic 71.0%, so $\geq$80% was not supported there. The dashed line gives BoundCell’s earliest possible stop with perfect data and 200 cells per donor and condition: 7, 8, 9, 13 and 22 donors for 10, 20, 30, 50 and 70%. With other cell numbers the value for 50% can be 12 (Supplementary Table 2). For claims of 10% and 20%, all three studies reached the claim at this earliest possible count (Randolph and Aquino also at 30%); stronger claims needed increasingly more donors than this floor. These are readouts from the same trajectories, not separate analyses or prospective sample-size predictions.

**E.** Randolph: 276 orders (83.6%) stopped at 8 donors, 51 (15.5%) at 9 and 3 (0.9%) at 10; median 8. Aquino: 290 (87.9%) at 8 and 40 (12.1%) at 9; median 8. Soskic: 86 (26.1%) at 8, 160 (48.5%) at 9, 72 (21.8%) at 10 and 12 (3.6%) at 11; median 9. Every order supported the claim, and none needed more than 11 donors. For Randolph (90-donor pool) and Soskic (105-donor pool), 330 fixed random orders of the pool were used; each Soskic order lists 90 of the 105 donors, and only the first 45 donors of an order are used. For Aquino (222-donor pool), the primary order and 329 random permutations (PCG64) were used. The orders of one study share one donor pool; they show how much the stop depends on the recruitment order, not 330 independent studies or a prospective success rate.

**Other check schedules.** With checks after every 2 donors, the three primary orders also stopped at 8 donors. With checks only at 10, 20, 30, 40 and 45 donors, all three stopped at 10 donors, and 318 of the 330 Soskic orders stopped at 10 and 12 at 20. These were the checks of the replays as first run. The check after every donor in Fig. 2 is a later reanalysis of the same orders and scores; the guarantee permits it because it holds at every donor count (Supplementary Note 1, Theorem 2). Fig. 3B compares batch sizes in simulation.

### 3 Figure 3

**A, data.** Within a donor, control scores are normal with the donor’s baseline as mean and SD 1 (the cell-to-cell SD); baselines vary between donors with SD 0.3. “All cells rise $d$ SD”: every treated score is shifted by $d$. “40% of cells rise 2 SD”: each treated cell independently rises by 2 SD with probability 0.4. “Differ in noise”: a donor’s cell-to-cell SD is $\exp(Z)$ with $Z \sim N(0, 0.5^2)$, independent of the baseline, while the rise stays at $d$ SD of a typical donor. “1 in 10 go down”: each donor independently has probability 0.1 that its cells fall by the same amount. “1 in 5 don’t respond”: each donor independently has probability 0.2 of no change. All combinations use 200 cells per donor and condition. The true share of responding cells is 100%, 100%, 90% and 80% in the four columns of the rows in which all cells rise, and 40%, 40%, 36% and 32% in the row in which 40% of cells rise.

**A, numbers and bars.** Each combination was simulated in 2,000 studies that could recruit up to 1,000 donors, with checks from the 8th donor on. Studies not supported within 1,000 donors count as needing more than 1,000. The dark blue bar, on a track from 0 to 50%, is the most the data can prove, $\theta_{\mathrm{ID}}$, computed from the generating model by numerical integration (Supplementary Note 1); when all cells rise by $d$ SD and donors respond alike, it is $2\Phi(d/2) - 1$: 38.3%, 23.6% and 15.9% for $d = 1$, 0.6 and 0.4. The cell marked “$> 1{,}000$” (all cells rise 0.6 SD, 1 in 10 go down) has a bar just above the claim (21.3%); the claim was supported within 1,000 donors in 0.2% of its 2,000 studies. In the cells marked “cannot be proven” the bar lies below 20%, and no study supported the claim within 1,000 donors.

Table 1: Donors needed and support within 45 donors in Fig. 3A. Median (interquartile range) of the donors at which the claim was first supported (2,000 studies, up to 1,000 donors); share of studies supported within 45 donors (10,000 studies).

| Cells | Donors | Most the data can prove | Donors needed | Supported within 45 |
| --- | --- | --- | --- | --- |
| All rise 1 SD | respond alike | 38.3% | 23 (23–24) | 100% |
| | differ in noise | 41.1% | 23 (21–26) | 100% |
| | 1 in 10 go down | 34.5% | 37 (30–46) | 73% |
| | 1 in 5 don’t respond | 30.7% | 41 (34–49) | 64% |
| All rise 0.6 SD | respond alike | 23.6% | 114 (104–125) | 0% |
| | differ in noise | 26.2% | 78 (65–94) | 3% |
| | 1 in 10 go down | 21.3% | $> 1{,}000$ | 0% |
| | 1 in 5 don’t respond | 18.9% | cannot be proven | 0% |
| 40% rise 2 SD | respond alike | 27.4% | 55 (52–58) | 0.8% |
| | differ in noise | 27.1% | 75 (66–85) | 0.5% |
| | 1 in 10 go down | 24.6% | 108 (89–135) | 0% |
| | 1 in 5 don’t respond | 21.9% | 296 (204–426) | 0% |
| All rise 0.4 SD | all four patterns | 12.7–17.8% | cannot be proven | 0% |

Nine of the 16 combinations were also part of an independent confirmation run of 32 scenarios, whose design and acceptance criterion were fixed in advance and which also varied the baseline SD (0.3 or 1) and the number of cells (200 or 1,000). The stored experiments of the confirmation run for these nine were reanalysed with the schedule of panel A, a check after every donor from the 8th. The share of studies supported within 45 donors then differed between the two runs by at most 1.25 percentage points (1 SD rise, 1 in 10 donors go down: 73.90% here, 72.65% in the confirmation run). With this schedule, changing the baseline SD, the number of cells or both in the confirmation run changed the share by at most 4.55 percentage points (1 in 10 go down: 71.85–76.40%; 1 in 5 don’t respond: 64.48–68.85%; the other seven combinations: at most 1.08 percentage points). The simulations of panel A are exploratory.

**B.** Six scenarios of the confirmation run, 10,000 experiments each, up to 45 donors: every cell rises by 1 SD, and donors respond alike (baseline SD 0.3 or 1; 200 or 1,000 cells per donor and condition) or differ in noise (baseline SD 0.3 or 1; 200 cells). Every schedule starts with a first batch of 8 donors and continues with batches of $k = 1$ (checks at 8, 9, …, 45), 2 (8, 10, …, 44, 45), 5 (8, 13, …, 43, 45) or 10 donors (8, 18, 28, 38, 45).

- The mean number of donors used was 23.3, 23.8, 24.8 and 28.1 for $k = 1$, 2, 5 and 10, and the mean number of checks 16.3, 8.9, 4.4 and 3.0. Compared with $k = 1$, the displayed values differ by +0.5, +1.5 and +4.8 donors.
- A study can stop only after a batch has been analysed, so donors added after the evidence was already sufficient are used in vain: on average about half a batch, $(k - 1)/2$. Batches of up to 5 donors therefore cost on average under 2 extra donors, and batches of 10 about 5. Checks cost analysis runs, not donors.
- With other donor patterns (every cell rises 1 SD; four scenarios each), the cost is similar. When 1 in 10 donors go down, the mean number of donors rises from 36.3 ($k = 1$) to 39.5 ($k = 10$), and support within 45 donors falls from 74% to 71%; when 1 in 5 don’t respond, from 39.0 to 41.6 donors and from 67% to 64% (Source Data B). Support falls slightly with larger batches because the guaranteed minimum can cross 20% briefly and fall back, and widely spaced checks can miss such crossings.
- Frequent checks do not inflate errors, because the guarantee holds at any data-dependent stopping point; in the simulations of Fig. 5A it was checked after every donor.
- The confirmation run itself checked at 10, 20, 30, 40 and 45 donors. With that schedule the six scenarios used 29.4 donors on average, and each was supported in all 10,000 experiments, with a simultaneous one-sided exact Clopper–Pearson lower limit of 99.9452% against a criterion of 80% fixed before the run. Panel B is an exploratory reanalysis of these stored experiments; no new simulation was performed for it.

### 4 Figure 4

**A.** The three studies, cell types and scores of Fig. 2A–C and the 330 recruitment orders per study of Fig. 2E. For each order, cells were drawn at random within each donor and condition. The draws are nested, so the 5 cells are among the 10, and so on. Donors with fewer cells than the level kept all of theirs; this affects Aquino at 50 cells (2.7% of donors) and 100 cells (32.4%). With all captured cells, the smaller of the two conditions has a median of 668, 121 and 819 cells per donor (Randolph, Aquino, Soskic).

- Every order supported $\geq$20% within 45 donors at every level. $\geq$50% was supported in every order except one Soskic order with 5 cells. The 10th–90th percentiles are in Source Data.

- From 20 cells per donor and condition, every study is within one donor of its value with all cells ($\geq$50%: 15, 14 and 19 donors, against 14, 14 and 18); from 100 cells the values are the same.
- With all cells, the medians are 8, 8 and 9 donors for $\geq$20%, as in Fig. 2E, and 14, 14 and 18 for $\geq$50%. The primary orders of Fig. 2A–C gave 14, 14 and 16.
- With 5 cells, $\geq$50% needs 18, 18 and 23 donors. Part of this increase comes from BoundCell itself: each donor’s evidence is read at quantiles of its own control cells, and with 5 control cells one donor can show less evidence. On perfectly separated data, the earliest possible stop therefore rises from 8 to 9 donors for $\geq$20% and from 13 to 17 for $\geq$50%.
- The three studies have strong responses. With weaker responses, the noise of a finite number of cells weighs more, so more cells per donor may be needed.

**B.** For each of the 330 orders, the first 8, 12, 24 or 40 donors were used, with 120, 80, 40 or 24 cells per donor and condition drawn as in A. For Aquino, each order was restricted to the 112 of 222 donors with at least 120 B cells in both conditions, so every design draws from the same donors; all Randolph and Soskic donors have at least 300 cells per condition.

- Median guaranteed minimum after the last donor: Randolph 24%, 44%, 65% and 73%; Aquino 25%, 46%, 66% and 75%; Soskic 16%, 36%, 56% and 64% for 8, 12, 24 and 40 donors.
- With 8 donors, $\geq$20% was supported in 78% (Randolph), 85% (Aquino) and 24% (Soskic) of orders. With 24 donors, $\geq$50% was supported in 100%, 100% and 97% of orders; with 40 donors, in all orders.
- With perfectly separated data, BoundCell could guarantee at most 28.3%, 50.1%, 73.3% and 81.4% with these designs (Supplementary Note 1). With 8 donors, no data can lift the guaranteed minimum above 28.3%, so the design with the most cells per donor is capped by its number of donors.

**C.** Kang et al. (2018): PBMCs of 8 patients with systemic lupus erythematosus, each sample split into IFN-$\beta$-stimulated and control portions for 6 h; 1,488 control and 1,392 treated B cells in total, 32–495 per donor and condition. Score: the MSigDB Hallmark interferon-$\alpha$ response, computed as in Fig. 2; the original study analysed cell-type-specific responses to IFN-$\beta$, and the gene set comes from outside these data.

- *These 8 donors*: at least 63% of B cells responded. This claim concerns only the 8 donors measured. Each donor’s control and treated distributions receive simultaneous DKW bands ($\alpha/8$ per donor, split equally between the two conditions), and the donors’ guaranteed minima are averaged with equal weights. Without the sampling correction, the donors’ minima average 96%. The construction is validated in Supplementary Fig. 5a.
- *Future donors*: at least 25%, from the paired inference of Fig. 2 after all 8 donors; the value is the lowest over all 40,320 orders of the 8 donors (median 26.0%, range 25.8–27.2%), and $\geq$20% is supported in every order. Because the donors are patients with lupus, “future donors” means future patients from the same population.
- *Limit*: even with perfectly separated data and Kang’s cell numbers, BoundCell can guarantee at most 28.2% with 8 donors; Kang’s data come within about 2 percentage points of this limit. A $\geq$50% claim would need at least 12–13 donors (Fig. 2D; Supplementary Table 2).
- *Not specific to Kang*: the first 8 donors of the primary order of each Fig. 2 study show the same contrast. These 8 donors: at least 79% (Randolph), 67% (Aquino) and 75% (Soskic); future donors: at least 23%, 25% and 21%, the values of Fig. 2A–C at 8 donors.
- The two rows answer different questions with different procedures; the result for the 8 donors is not an estimate for the population.

### 5 Figure 5

**A.** 14 scenarios $\times$ 50,000 simulated paired experiments (700,000 in total), each followed for up to 80 donors with 20 cells per donor and condition unless stated. An experiment counts as held only if the guarantee held after every donor, from the first to the 80th; this covers checking after every donor and therefore any coarser schedule. The scenarios were built to push the guaranteed minimum above the truth (unlike those of Fig. 3, in which every claim was true). Rows:

- *No cell rises* (2 scenarios): true share 0. In one scenario every cell keeps its score; in the other, cells fall in half the donors and the rest stay unchanged.
- *Same data, different pairing* (1): half the cells rise and half fall (true share 50%); the measured cells are identical to those of the scenario in which every cell keeps its score.
- *True share at the claim* (3): 19%, 20% or 21% of cells rise, just below, at and just above the 20% claim.
- *Some donors don’t respond* (5): 40% or 70% of donors do not respond (they stay low, or are already high before treatment) and the rest respond fully (true share 60% or 30%). In one scenario, donor baselines are also shifted.
- *Ties, uneven or empty samples* (3): 85% of cells score zero in both conditions (true share 10%); each condition of a donor has either 1 or 100 cells (60%); or a condition captures no cells with probability 10% (30%).

The guarantee held in 100% of experiments in 9 scenarios and in 99.3–99.4% in the 5 scenarios with non-responding donors. In those 5, the minimum the data can guarantee equals the true share exactly, leaving no margin. All simultaneous Clopper–Pearson bounds correspond to at least 99.14% of experiments. Three further scenarios violate the method's assumptions: correlated measurement of a donor's two conditions, clonal cells, and selective capture (control keeps only low-scoring cells, treated only high-scoring cells, true share 0). Selective capture breaks the guarantee, as expected (Supplementary Table 4).

**B.** Setting: Randolph, influenza vs mock; 20 evaluation donors; all captured PBMCs pooled, without restriction to a cell type; the range for these donors uses $\alpha = 0.04$ shared by all 120 bands (20 donors $\times$ 2 conditions $\times$ 3 scores), and 0.01 was reserved for descriptive cell-type bands and not used. Model inputs were restricted to genes shared with the 1,000 most variable Kang genes. How each method links cells: CellOT and scDRP predict a treated profile for each control cell; scPRAM takes the largest entry of a Sinkhorn coupling in latent space; NDreamer takes the nearest control cell for each treated cell; CINEMA-OT uses a soft coupling with balanced marginals.

- *IFN module*: 30 genes selected in $CD14^+$ monocytes of 7 Kang donors for a consistent increase after IFN-$\beta$ stimulation (median donor-level stimulated-minus-control change, positive in at least 60% of donors). Many are monocyte genes, such as CCL2, CCL7, CCL8, IDO1, APOBEC3A, MS4A4A, IL1RN and TNFAIP6. Applied to influenza-exposed PBMCs of all types, it is a fixed test score, not a cell-type-matched readout of the influenza response. The data guarantee at least 52.1%, with no upper limit; 7 of 30 CellOT runs fall below this minimum.
- *Negative-control module*: 30 genes selected in the same Kang donors for a near-zero, direction-balanced stimulation effect. Most are rarely detected in blood cells, such as CHGB, SYCP3, CHRNA6, PDE6A, SERPINA9 and IL17RB. In the 20 evaluation donors, 96.1% of control cells and 96.4% of influenza cells score exactly zero, so the upper limit of 15.1% mainly reflects that nearly all cells are zero in both conditions. All 30 CellOT runs (46–100%) and all 30 scDRP runs ($\approx$96%) claim far more; for scDRP, the excess arises from control cells with zero score that are predicted to increase.
- The audit asks whether a model-derived share contradicts the data for a fixed score, a question that does not depend on what the score means biologically. The methods differ in task and training, so the panel does not rank them.

**C.** Within each Kang donor and cell type, the control cells were split at random into two nearly equal groups, one labelled treated: 8 donors $\times$ 4 cell types ($CD14^+$ monocytes, CD4 T cells, B cells, NK cells) $\times$ 100 splits = 3,200 splits. Each split was assessed with 5 scores (Hallmark interferon-$\alpha$ and interferon-$\gamma$ responses and three control gene sets), giving 16,000 evaluations. MELD was run on each donor and cell type (32 settings $\times$ 20 splits = 640 runs per smoothing setting) with its published thresholding workflow, which estimates each cell's relative likelihood of the treated label, fits a three-component Gaussian mixture and counts the treated cells in the highest class. Default smoothing: knn 5, $\beta$ 60; less smoothing: knn 3, $\beta$ 30; more smoothing: knn 10, $\beta$ 120. The tutorial's mitochondrial cell filter was skipped because the Kang matrix contains no mitochondrial counts. A method reported a response when its share exceeded zero. Shares of evaluations reporting a response: BoundCell 1 of 16,000 (0.006%); the same calculation without sampling correction 98.9%; threshold at the 95th percentile 95.3%; threshold minus control 43.7%; MELD 22.2% with default settings, 85.3% with less and 0.16% with more smoothing. These are observed rates, and the MELD results concern only this workflow, which its authors present as a demonstration. The 99th percentile line and the values for each setting are in the Source Data of Fig. 5C; simulations with known answers are in Supplementary Fig. 5b.
